# Five strategies for Mitigating Clinical Abnormal QTc Prolongation Profile of PROTAC and Molecular Glues by Cooperativity Tuning

**DOI:** 10.64898/2026.11.28.769922

**Authors:** Yang Li, Zuohang Qu, Jing Tan, Xingyu Cao, Xuan Cao

## Abstract

Over 40 PROTAC and more than 20 molecular glues are currently in clinical trials while a subset has been associated with severe, dose-limiting QTc prolongation leading to clinical holds or termination. Notably, these problematic compounds were consistently within the safe range in preclinic data (>10–30 µM). Understanding of this “Abnormal Toxicity” was crucial for rational design PROTAC and Molecular glue.

Herein, we proposed that this abnormal QTc prolongation toxicity was derived from ternary complex formation with hERG channel and introduce the Toxicity Enhancing Factor *ψ* (Cooperativity). Analysis of database reveals that PROTAC or molecular glue composed of high-affinity POI warhead with low-affinity E3 ligand are typically high positive Cooperativity. The coexistence of high positive Cooperativity and abundant expression of POI was the fundamental of abnormal QTc prolongation. Owing to standard hERG-HEK293 assay deficiently expresses various POI like native cardiomyocytes, preclinical screening couldn’t detect any ternary complex formation signal or obtain false results.

To mitigate this liability, we propose five actionable strategies to selectively lower undesired cooperativity with hERG, including (i) linker rigidification, (ii) steric shielding of undesired PPIs, (iii) E_3_-ligand/POI affinity tuning, (iv) E_3_ ligand full-replacement, (v) pro-drug protective design. These conceptually grounded approaches provide a framework for developing next-generation PROTAC and Molecular glue with lower risk of off-target cardiotoxicity.

## INTRODUCTION

Bifunctional molecules capable of inducing proximity between two proteins have transformed modern drug discovery.^1–4^ Prototypical examples include proteolysis-targeting chimeras (PROTAC) and molecular glues, which redirect E3 ubiquitin ligases to proteins of interest (POIs), triggering their ubiquitination and proteasomal degradation.^5–9^ PROTAC, first described by the Crews group in 2001, consist of a POI-binding warhead, an E3 ligase recruiter, and a connecting linker.^10,11^ Molecular glues, often smaller and more drug-like, achieve analogous proximity-induced degradation, historically exemplified by thalidomide and its IMiD derivatives.^12–14^ Both modalities offer profound advantages over traditional occupancy-based inhibitors, such as catalytic degradation, sustained target depletion, ability to tackle “undruggable” proteins, and the potential to overcome resistance caused by target mutation or overexpression.^15–19^ PROTAC add modular target specificity, while molecular glues boast superior drug-like properties (lower MW, better permeability) and serendipitous discovery potential, together expanding the degradable proteome and fueling next-generation therapeutics in oncology, neurodegeneration, *etc*.^20–23^(Fig. 1)

**Figure 1.**
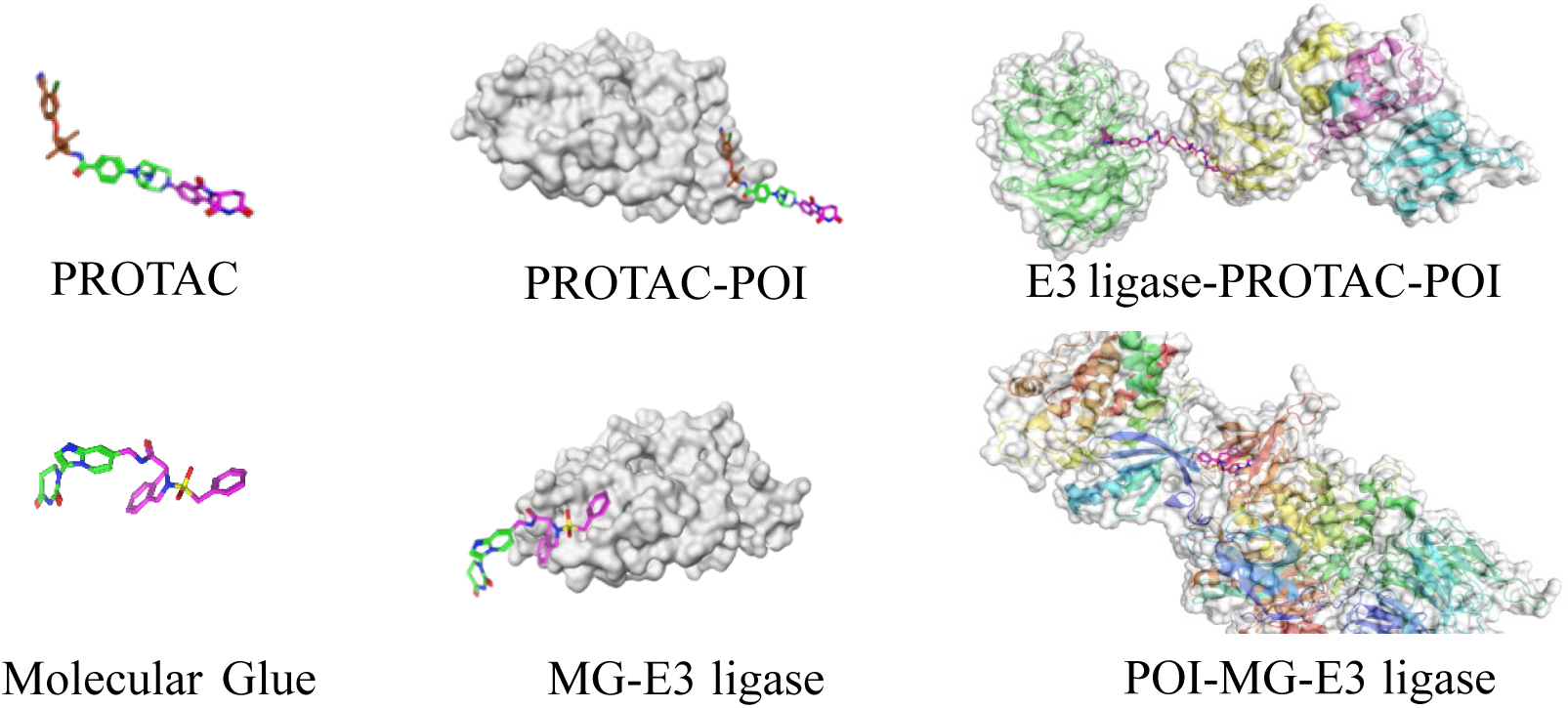
Typical bifunctional molecules: PROTAC, Molecular Glue, its binary complex and ternary complex.

As of late 2025, more than 40 PROTAC candidates and over 20 molecular glues have entered clinical trials, primarily in oncology and immunology.^24–28^ Overall safety profiles have been encouraging, with many compounds showing only mild, reversible toxicities. However, a troubling subset has encountered serious cardiotoxicity, manifested predominantly as QTc interval prolongation—a critical regulatory and clinical liability associated with risk of Torsades de Pointes and sudden cardiac death. Striking examples include: 1) FHD-609 and CFT8634 (BRD9 degraders): dose-limiting QTc prolongation and clinical hold/termination despite clean preclinical hERG data. 2) KT-474 (IRAK4 degrader): transient but clinically significant QTc prolongation leading to program discontinuation by Sanofi in 2025. 3) Molecular glue CC-90009 (GSPT1) and E7070 (indisulam, RBM39): terminated or halted in part due to severe, sometimes life-threatening QTc prolongation and arrhythmias.

Intriguingly, the majority of degraders exhibiting QTc liability share a common cereblon-recruiting IMiD (thalidomide-like) moiety, yet the parent IMiDs themselves (lenalidomide, pomalidomide) have been administered to hundreds of thousands of patients with no clinically relevant QTc signal in thorough QT studies. Furthermore, preclinical hERG patch-clamp IC₅₀ values for the problematic degraders were uniformly >10–30 µM, which well within accepted safety margins, indicating that conventional binary screening fails to predict the clinical outcome.

This discrepancy reveals a vulnerability unique to induced-proximity modalities. Unlike traditional inhibitors that form only binary complexes, degraders can simultaneously engage two proteins, forming ternary complexes stabilized by neomorphic protein–protein interactions (PPIs). When positive Cooperativity is high (α ≪ 1), ternary complex formation markedly enhances apparent affinity and functional potency. While this is desirable for target degradation, it becomes catastrophic when one partner is an off-target toxicity mediator such as the hERG potassium channel. When positive cooperativity strongly stabilizes an undesired ternary complex (e.g., POI–degrader–hERG), the effective functional blockade of hERG is amplified far beyond what the binary degrader–hERG interaction alone would predict. We term this phenomenon as “Toxicity-Enhancing Factor”, conceptually identical to *Ciulli*’s cooperativity parameter α widely used in the field. Here, extreme cooperativity converts a weak binary hERG binder into a potent functional blocker, manifesting as profound QTc prolongation in patients. The coexistence of high positive Cooperativity and abundant expression of POI was fundamental to the abnormal QTc prolongation. However, standard overexpressed hERG-HEK293 assays couldn’t detect any ternary complex formation (or associated effects) signal during preclinical screening, owing to the deficient expression of various POI or protein, ion channel like native cardiomyocytes. Understanding this phenomenon is of great value.

### Off-Target Cardiotoxicity Profile of PROTAC and Molecular Glue

Cardiotoxicity is a major reason for drug withdrawal.^29–32^ Regulatory agencies require dedicated cardiac safety assessments for high-risk drugs in early-phase studies.^33–36^ QTc prolongation is a specific arrhythmic risk in cardiotoxicity where the heart’s electrical repolarization phase lengthens, raising the chance of Torsades de Pointes (TdP), a dangerous ventricular tachycardia that can degenerate into sudden death. Thus, it stands out as one of the most critical safety signals of cardiotoxicity in clinical development, especially in oncology and preclinical drugs.

Currently, while no PROTAC-based therapies have yet been approved by FDA, over 40 PROTAC drug candidates and more than 20 molecular Glues are actively being evaluated in clinical trials. Holistically, cardiotoxicity of PROTAC or molecular Glues shows mild and reversible in clinic trial. For example, ARV-471, an estrogen receptor PROTAC, was smoother-only one percent had mild QT stretching, no serious heart hiccups. However, a few PROTAC and molecular glues still show some kind of cardiotoxicity including QTc prolongation. For KT-474 (IRAK4 degrader), while earlier Phase 1 data described no observed QTc prolongation, more recent Phase 2 findings have confirmed it as a notable issue. In June 2025, Sanofi announced it would discontinue further development of KT-474, citing the transient QTc prolongation observed in Phase 2 studies even though these profiles were still mild and safety. Besides, BRD9 PROTAC Degrader FHD-609 shows Significant QTc-focused Cardiotoxicity.^37^ Dose-limiting toxicities (DLTs) at 40-60 mg BIW included QTc prolongation and syncope. FDA partial hold (2023.03) paused escalation due to Grade 4 QTc in one patient. For another BRD9 degrader, CFT-8634, has been terminated, officially announced that the decision is due to its ineffectiveness in treating heavily pre-treated patients with synovial sarcoma and SMARCB1-null tumors. However, serious cardiotoxicity including 6.3% Grade 3+ QTc prolongation (>500 msec or Δ >60 msec) accompanied 9.4% Grade 1-2 T-wave inversion seems more likely the reason of the decision. For molecular glue, as of 2025, cardiotoxicity has contributed to the discontinuation of at least two molecular glues from clinical trials. CC-90009 is a cereblon (CRBN)-based molecular glue for degradation of GSPT1.^38^ The phase II trial was terminated officially announced due to suboptimal efficacy in the acute treatment phase.

However, dose-limiting toxicities probably be another reason which was observed in the Phase II CC-92480-001 trial, particularly grade 3/4 cardiac events including QTc prolongation and elevated cardiac biomarkers like troponin.^39,40^ Another case was Indisulam (E7070), functions as a sulfonamide-based molecular glue that hijacks the CRL4-DCAF15 E_3_ ligase complex to degrade RBM39.^41,42^ It advanced to Phase II trials in the early 2000s for advanced solid tumors (e.g., NCT00054841). The trials were terminated^43–46^ possibly due to the limited response of cancer patients and serious adverse reactions including emerging cardiotoxicities, primarily dose-dependent QTc prolongation exceeding 500 msec in 8-12% of participants.^47,48^ All openly reported QTc prolongation profile for PROTAC and molecular Glue were listed in Table 1.

**Table 1.** The QTc prolongation profile of reported PROTAC and molecular glue.

| ID | POI | E<sub>3</sub> ligand | QTc prolongation profile |
|---|---|---|---|
| ARV-471 | ER | CRBN | Phase 1/2 (n=60+): 3 case Grade 3 >500 msec (1.6%) and 8 case Δ >60 msec (2.6%). 5% any-grade >30 msec; average Δ=10.9 msec with range 8.2-13.6 msec, confounded by QT-prolonging meds.<sup>49,50</sup> FDA Caution. |
| ARV-110 | AR | CRBN | Phase 1 (n=120): Grade 2 (>480 msec) in 2.5% (increases 35-45 msec), reversible; one Grade 3 (510 msec) with hypokalemia. 4% Δ >30 msec, higher in elderly.<sup>51,52</sup> |
| NX-2127 | BTK/IKZF 1/3 | CRBN | Phase 1 (n=100): Grade 2 in 4% (+35 msec at 800 mg); one Grade 3 (495 msec) with renal impairment. 7% Δ >30 msec, lower than ibrutinib (12%). No arrhythmias. Exclude >470 msec; reduce to 600 mg if >500 msec.<sup>53,54</sup> |
| BMS-986365 | AR | CRBN | Phase 1/2 (n=68): Asymptomatic prolonged QTc in 47% (all grades; Grade 3 in 9-10%, e.g., >500 msec or Δ >60 msec increase, primarily at > 600 mg BID). Associated with bradycardia (34%, all Grade 1-2). No Grade 4 events, TdP, arrhythmias, heart failure, or discontinuations due to QTc.<sup>55-57</sup> |
| KT-474 | IRAK4 | CRBN | A non-adverse, non-dose dependent, self-limiting mean 10-20 msec prolongation of QTc was identified after multi dosing in MAD, with QTc remaining within normal range.<sup>58-60</sup> Terminated by Sanofi (2025). |
| DT2216 | BCL-XL | VHL | Phase 1 (n=30): QTc prolongation Grade 2 in 6.7% (40-50 msec at 1.5 mg/kg), with antifungals; one Grade 3 (505 msec) resolved post-hold. 10% Δ>30 msec, infusion-related. No TdP. Exclude >450 msec; continuous ECG during infusion.<sup>61-63</sup> |
| FHD-609 | BRD9 | CRBN | Significant, QT-focused. Dose-limiting toxicities (DLTs) at 40-60 mg BIW included QTc prolongation (>500 msec; 20%) and syncope (2 Grade3 events). T-wave inversions preceded QTc changes at 38%; 13% had Δ >60 msec increase from baseline.<sup>64</sup> FDA partial hold (2023). |
| CFT8634 | BRD9 | CRBN | Preclinical hERG inhibition IC<sub>50</sub> >30 µM.<sup>65</sup> TEAEs lead to treatment interruption. 6.3% Grade 3+ QTc prolongation (>500 msec or Δ >60 msec); 9.4% Grade 1-2 T-wave inversion; ~3.1–18.6% all-grade cardiac AEs (n=~32 patients).<sup>62</sup> Terminated 2024. |
| CC-122 | IKZF1/3 | CRBN | QTc prolongation (Grade 2–3); ventricular arrhythmias (Grade 3); asymptomatic LVEF decline, ~8–15% all-grade cardiac AEs (n=~250 patients); 4% Grade 3+ QTc (>500 msec or Δ >60 msec).<sup>66,67</sup> |
| Indisulam (E7070) | RBM39 | - | Preclinical hERG inhibition IC<sub>50</sub> ~15 µM, but clinical incidence is high. In Phase 2 , Grade 3 QTc prolongation in 8% (3/42; max Δ =+75 msec, QTcF >500 msec), with 1 TdP event (Grade 4, resolved).<sup>37,43,44,68</sup> Terminated 2000. |
| Eragidomide ( CC-90009) | GSPT1 | CRBN | Preclinical hERG inhibition IC<sub>50</sub> 10~20 µM, QTc prolongation was observed in ~15% of patients overall, at higher doses, with incidences rising to 20-25%. In Phase 2, Grade 2 Moderate QTc F increase Δ >30–60 msec from baseline. <sup>47,48</sup> Terminated 2021. |

### Structural Moiety Analysis of Problematic Compounds

Table 1 showed that eight PROTAC are all reporting QTc prolongation cardiotoxicity (grade 1-3 events included). Among these report PROTAC, six PROTAC were show mild and reversible QTc prolongation (several cases of QTc prolongation Δ >30 msec), while FHD-609 and CFT-8634 show significant QTc prolongation (13% Δ >60 msec increase from baseline). We first noticed that the degradation POI of these PROTAC were diverse, including AR, ER, IRAK4, BTK, and BRD9, *etc*. That means the QTc prolongation cardiotoxicity probably has no relationship with its degradation target POI. Because it seems unlikely that the degradation of each POI would lead to the same cardiotoxicity. Furthermore, in a presentation statement of KT-474 phase 1 summary by Kymera officer, they mentioned that the subsequent analysis suggests that QTc prolongation was likely caused by ion channel binding, not degradation.

Thus, we analysis the molecular structure of all these eight reported PROTAC and found that except for DT-2216, all other PROTAC share the same IMiDs moiety (Fig. 2). That may give us some indications that IMiDs moiety might be related to its QTc prolongation cardiotoxicity. Interestingly, *Maria Palmisano et al* report that IMiDs such as lenalidomide has no QTc prolongation signal at therapeutic and supratherapeutic doses in the thorough QT study conducted in healthy men (QTcI Least Square Mean < 3 msec in 10 mg and 50 mg dosage).^69^ It more seems like cardiotoxicity of these PROTAC has “gaining” or “enhancing”.

**Figure 2.**
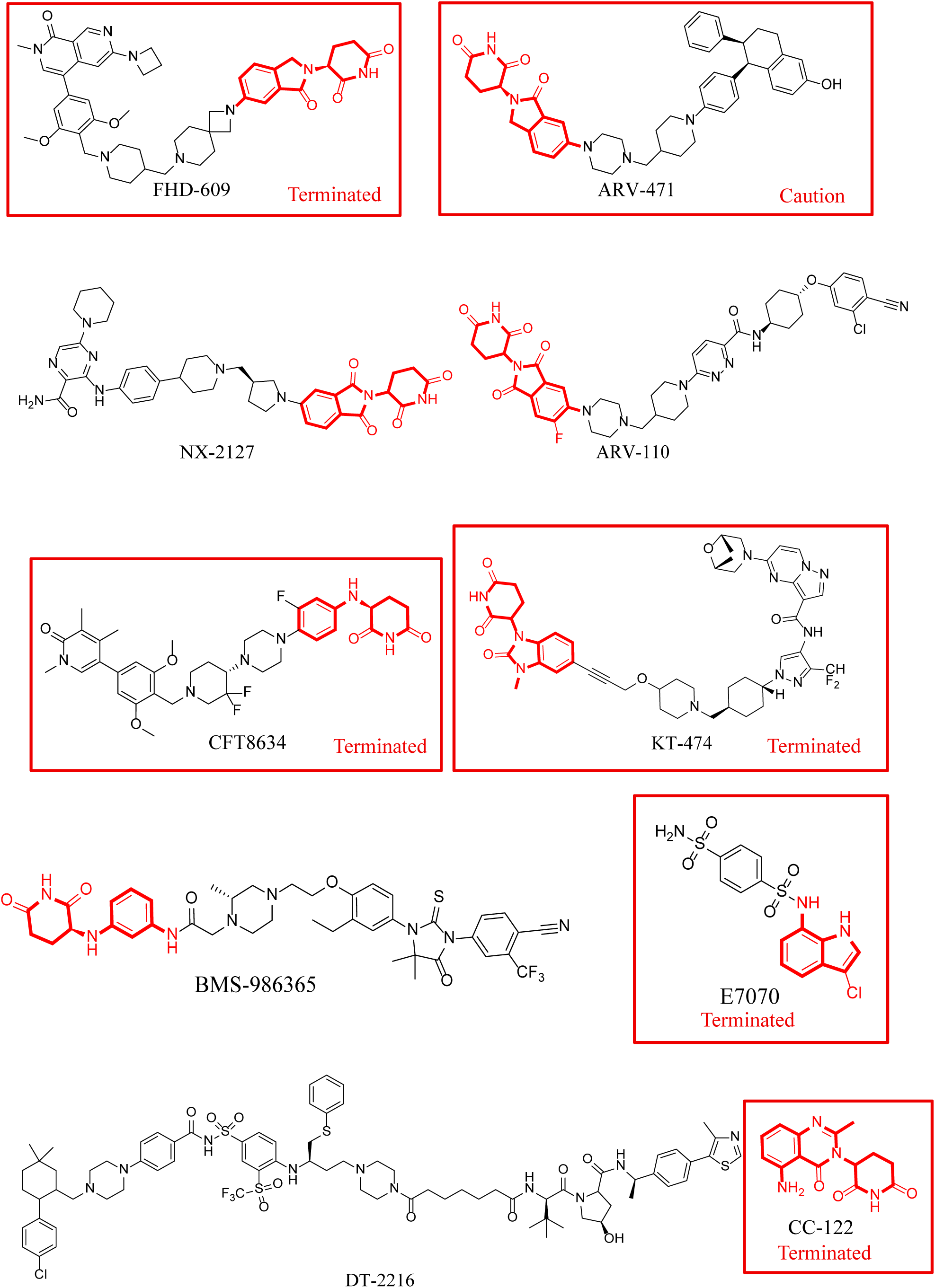
The chemical structure of report cardiotoxicity potential PROTAC and molecular glue in Table 1.

Moreover, for PROTAC CFT-8634 and molecular glue CC-90009 and E7070, the QTc prolongation cardiotoxicity was much more serious than expected because the preclinical data of hERG inhibition IC_50_ being in the safe range (>10∼20 μM). It more looks like QTc prolongation cardiotoxicity has “enhancing” in clinical trial than preclinic assay.

Thus, elucidating and understanding the reason for these “gaining” or “enhancing” cardiotoxicity phenomenon would benefit for better design PROTAC or molecular glue. Here we proposed a hypothesis that these “gaining” or “enhancing” cardiotoxicity phenomenon were driven by Cooperativity which can be represent as “Toxicity enhancing Factor” *ψ*.

### Toxicity-Enhancing Factor ***ψ*** and Its Distribution

During the binding process, traditional small molecules were totally embedded in the binding cavity of the protein forming a binary complex, which means traditional small molecules were “protected” by protein and can’t forms the ternary complex anymore. Bifunctional small molecules were quite different from traditional small molecules. After one terminal part binding with one kind of receptor or protein and forming a binary complex, the other part of bifunctional molecules should be exposed in solvent thus having the potential to further bind with another receptors or proteins, thus pull everything together into a ternary complex (Figure 3A). With these two protein pulled spatially close, the extra binding interaction occurred in the PPI (protein-protein interface). This protein-protein interaction bridged by bifunctional small molecules is the most fundamental difference between traditional small molecules and bifunctional small molecules. Ciulli’s Cooperativity *α* is the most important factor used to describe the strength of protein-protein interactions.

**Figure 3.**
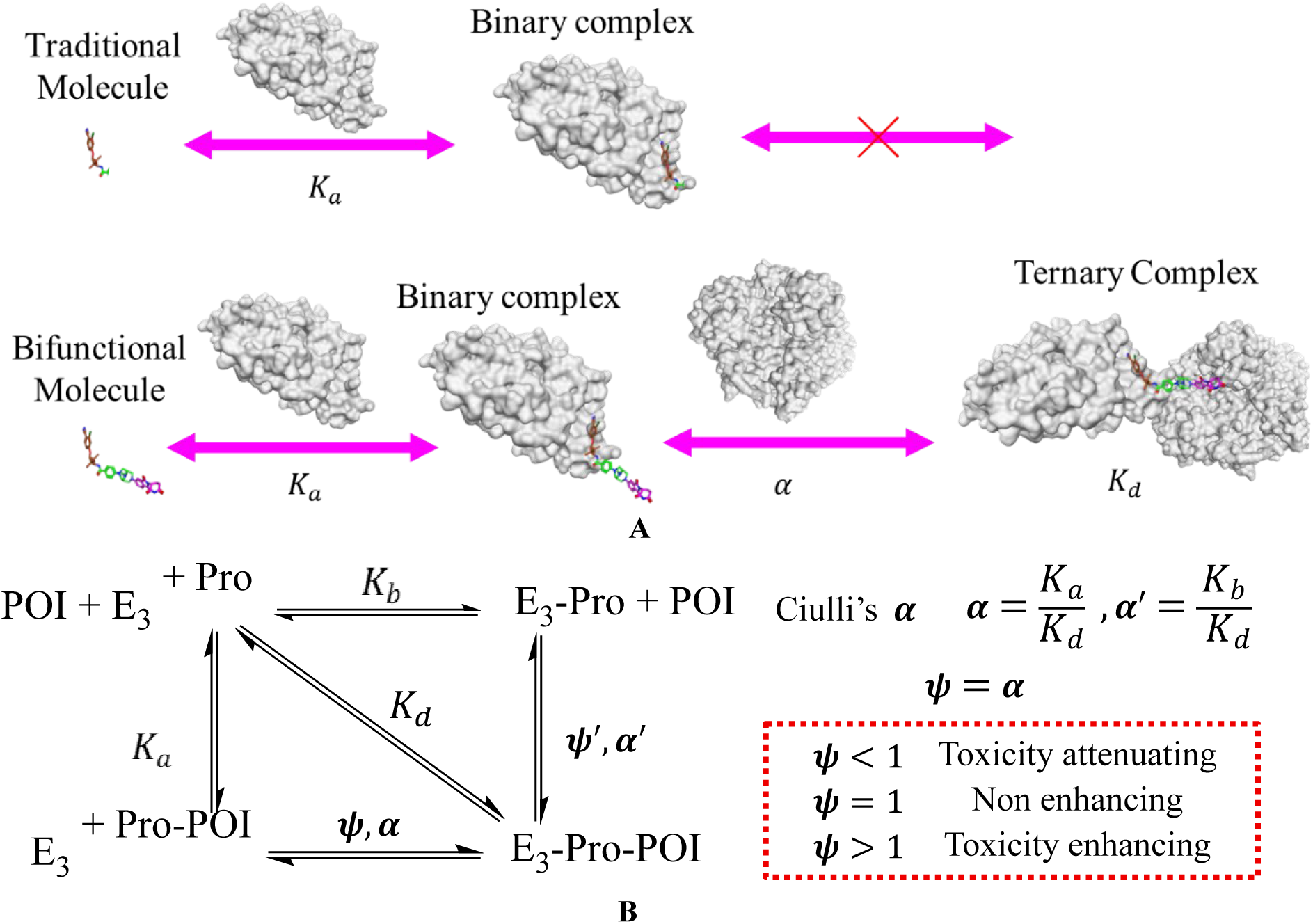
A) The difference between traditional small molecules and bifunctional small molecules binding with protein. B) The diagram for Ciulli’s Cooperativity *α* and Toxicity enhancing factor ***ψ***.

In 2017, *Alessio Ciulli et al* redefined Cooperativity *α* as the ratio of the binary dissociation constant *K_a_* and the ternary dissociation constant *K_d_*.^70,71^ Since then, *Alessio Ciulli et al* and many researchers were using the factor in their work.^72–75,76,77^ They also defined Cooperativity *α* < 1 as negative cooperative, Cooperativity *α* > 1 as positive cooperative and non-cooperative as Cooperativity *α*=1 (Figure 3B). In the context of the thermodynamic cycle describing the sequential formation of binary (POI–ligand) and ternary (POI–ligand–partner) complexes, the cooperativity factor α carries the following mechanistic implications:

When *α* = 1, the formation of the ternary complex is neutral with respect to the binary complex. Although a fraction of the binary complex is converted to the ternary species, this process does not perturb the equilibrium free concentration of the protein of interest (POI). Consequently, the pool of free, functionally active POI remains unchanged.

When *α* > 1, the ternary complex is thermodynamically favored over the binary complex. Conversion of the binary complex to the more stable ternary species displaces the initial POI–ligand equilibrium toward additional POI recruitment. This results in a net depletion of free POI, thereby manifesting as enhanced apparent potency (i.e., a lower IC_50_).

When *α* < 1, the ternary complex is less stable than expected from independent binding. The equilibrium shifts in the opposite direction, preserving or even increasing the free POI concentration relative to the non-cooperative case. (i.e., a higher IC_50_).

Although not all proteins of interest (POIs) directly mediate cellular toxicity, certain targets, most notably off-targets such as the hERG potassium channel, are strongly associated with adverse biological effects (e.g., cardiotoxicity). When the thermodynamic cycle and ternary-complex formation involve such an unfavorable or liability-conferring target, positive cooperativity (α > 1) drives greater depletion of the free target population than would be achieved by binary interaction alone, thereby amplifying the observed toxicological response. Accordingly, we propose reinterpreting *Ciulli*’s Cooperativity *α* as “Toxicity-Enhancing factor ***ψ***.” This factor ***ψ*** quantitatively captures the extent to which ternary-complex formation potentiates apparent toxicity across different POIs, providing a unified thermodynamic framework to rationalize and predict liability-enhancing behavior in proximity-inducing modalities.

We then statistically analyzed all reports ***ψ*** data from database PROTACDB 3.0 and obtained 170 suitable data. In these cases, 26 ternary complex (15.3%) was 10∼100-fold more stable and 6 ternary complex (3.5%) was over 100-fold which far stable than binary complex (Figure 4A), over 80% ternary complex shows unstable or closely stable than binary complex (<10 fold) (Table S1 and Figure 4B). That means binary complex of PROTAC have some kind of risk for potentially higher toxic and abnormal side effects such as cardiotoxicity occur when strong protein-protein interactions happen. Same phenomenon happened in molecular glue, based on reported dissociation constant of binary complex and ternary complex, we found approximate 80% molecular glue show *ψ* > 5-fold and 30% *ψ* > 100-fold (Table S2). That means molecular glue have more potential toxicity and side effects than PROTAC.

**Figure 4.**
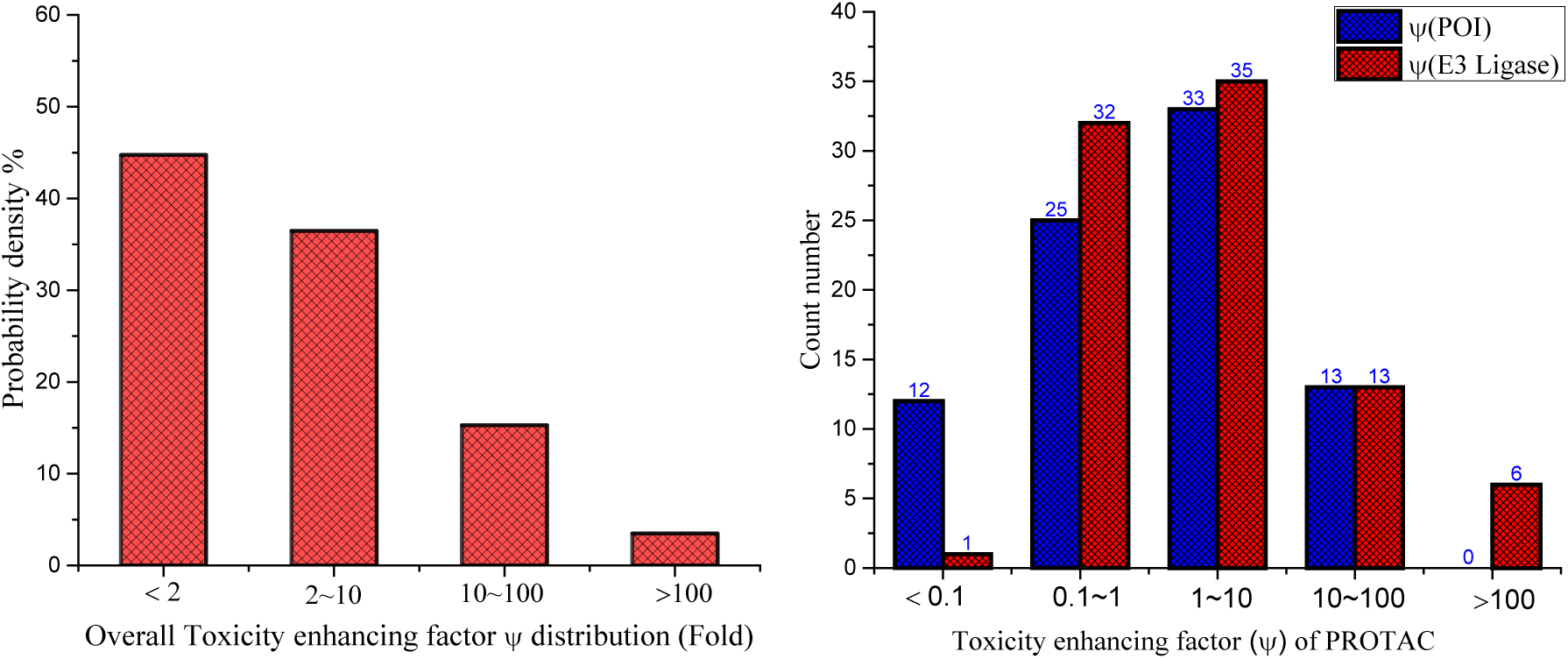
A) The statistical distribution of Toxicity enhancing factor ***ψ*** of PROTAC. B) A separate statistic distribution of toxicity enhancing factor ***ψ*** of PROTAC-POI and PROTAC-E3 ligase.

According to Figure 4B, the distribution of the toxicity-enhancing factor *ψ* differed slightly between the POI and the E3 ligase. Notably, all cases with *ψ* exceeding 100-fold involved PROTAC that form ternary complexes and share a common feature: weak E3 ligase binding affinity. This observation is consistent with physicochemical principles. In the PROTAC–E3 ligase binary complex, the POI-targeting warhead is solvent-exposed. Strong warhead affinity favors rapid capture of the POI, stabilizing the ternary complex over the binary one. In contrast, weak affinity warhead, coupled with the energetic cost of conformational rearrangement for ternary complex formation, hinders stable ternary complex assembly. Thus, PROTAC composed of high-affinity POI warhead with low-affinity ligand are more prone to elevated *ψ* values to ligand (if targeting off-target protein, likely enhancing toxicity).

### Structural Biology of hERG-IMiDs Relationship

To investigate potential interactions between IMiD-based PROTAC or molecular glue and the hERG channel, we modeled the binding pose of lenalidomide (a representative IMiD) with hERG. Figure 5A shows a docking pose of lenalidomide with hERG in which the piperidine-2,6-dione (glutarimide) moiety engages the central cavity of the hERG pore through weak binding (Maestro 13.3, Docking Score = –5.37, represent IC_50_>30 μM, perfectly fit the clinical data), while the phthalimide ring projects outward into solvent, which closely mirroring its vectorial orientation in crystallo-graphically characterized CRBN–IMiD–CK1α ternary complexes (Figure 5B).

**Figure 5.**
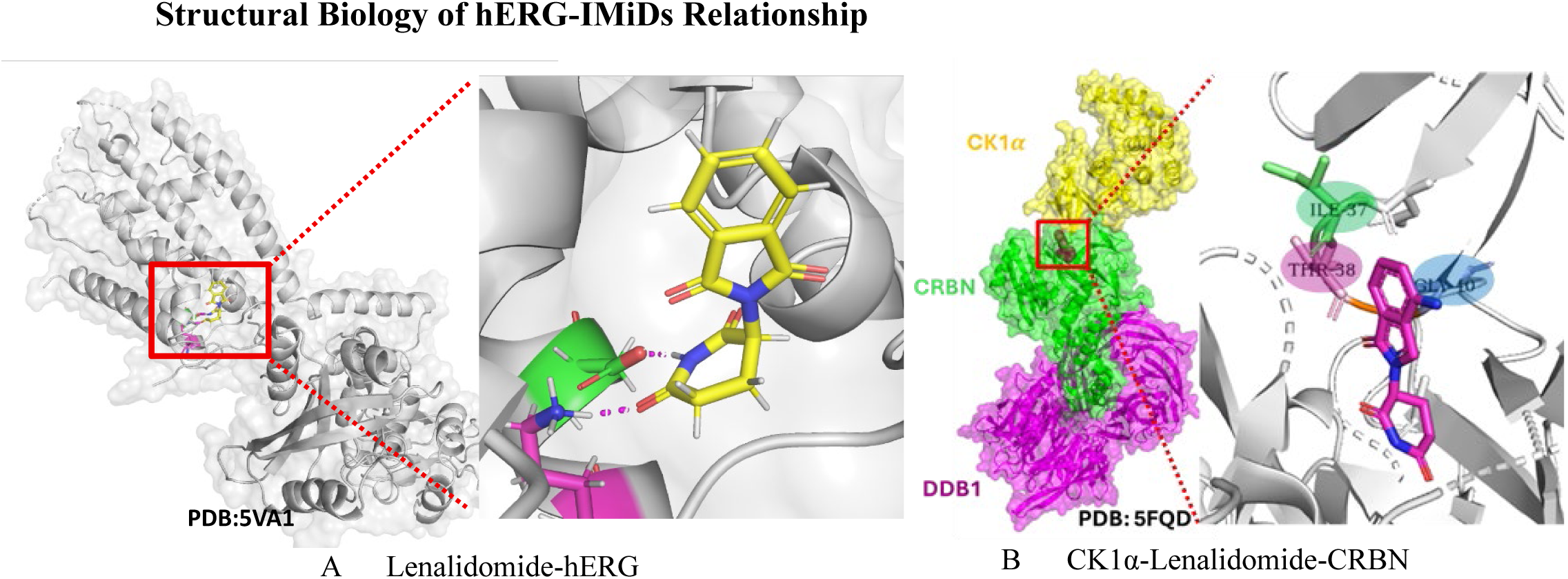
A) The docking image of Lenalidomide-hERG complex, enlarged image was listed at right side.(hERG PDB: 5VA1). B) The binding pose of Lenalidomide in molecular glue ternary complex (PDB:5FQD).

This conserved geometry is critical because it enables two complementary pathways for ternary complex formation. In a binary degrader–hERG complex, the solvent-exposed phthalimide ring positions the linked POI warhead/linker to recruit an abundantly expressed POI via neomorphic protein–protein interactions (PPIs). Conversely, in a binary degrader–POI complex (with phthalimide buried in POI), the exposed glutarimide could similarly engage hERG. When these new PPIs confer strong positive cooperativity, the resulting ternary complex (hERG–degrader–POI) is dramatically stabilized beyond the weak intrinsic binary affinity, amplifying functional channel blockade. Thus, combined with the result that high-affinity POI warhead with low-affinity ligand are more prone to elevated *ψ* values to ligand, the canonical IMiDs binding mode provides compelling structural evidence for the biological feasibility of POI–degrader–hERG ternary complexes in cardiomyocytes, posing a latent cardiotoxicity risk.

### Simulation of BRD9-Related Ternary Complexes

To the best of our knowledge, clinically significant QTc prolongation has not been reported for conventional BRD9 inhibitors (BI-7273, I-BRD9, et al). Parent IMiDs themselves also show no clinical QTc liability. Further, no published evidence currently demonstrates that BRD9 depletion would induce QTc prolongation. Thus, this emergent cardiotoxicity was fully unexplainable by traditional binary occupancy theory. To provide a structural basis for clinically observed cardiotoxicity, we performed molecular modeling and protein-protein docking to simulate the potential ternary complex of hERG-FHD609-BRD9 (Figure 6A-6C). Our model reveals that FHD-609 acts as a neomorphic molecular bridge, effectively tethering the BRD9 protein to the outer vestibule of the hERG channel. Specifically, the side chain of Lys538 on the hERG channel forms robust hydrogen bonds with the piperazine/pyrimidine core of the degrader, while an auxiliary aromatic stack is observed between the ligand’s aryl moiety and Phe44, Tyr106 of BRD9, further locking the ternary architecture (Figure 6D). These large neomorphic PPIs create an estimated high Toxicity-Enhancing (*ψ* > 100).

**Figure 6.**
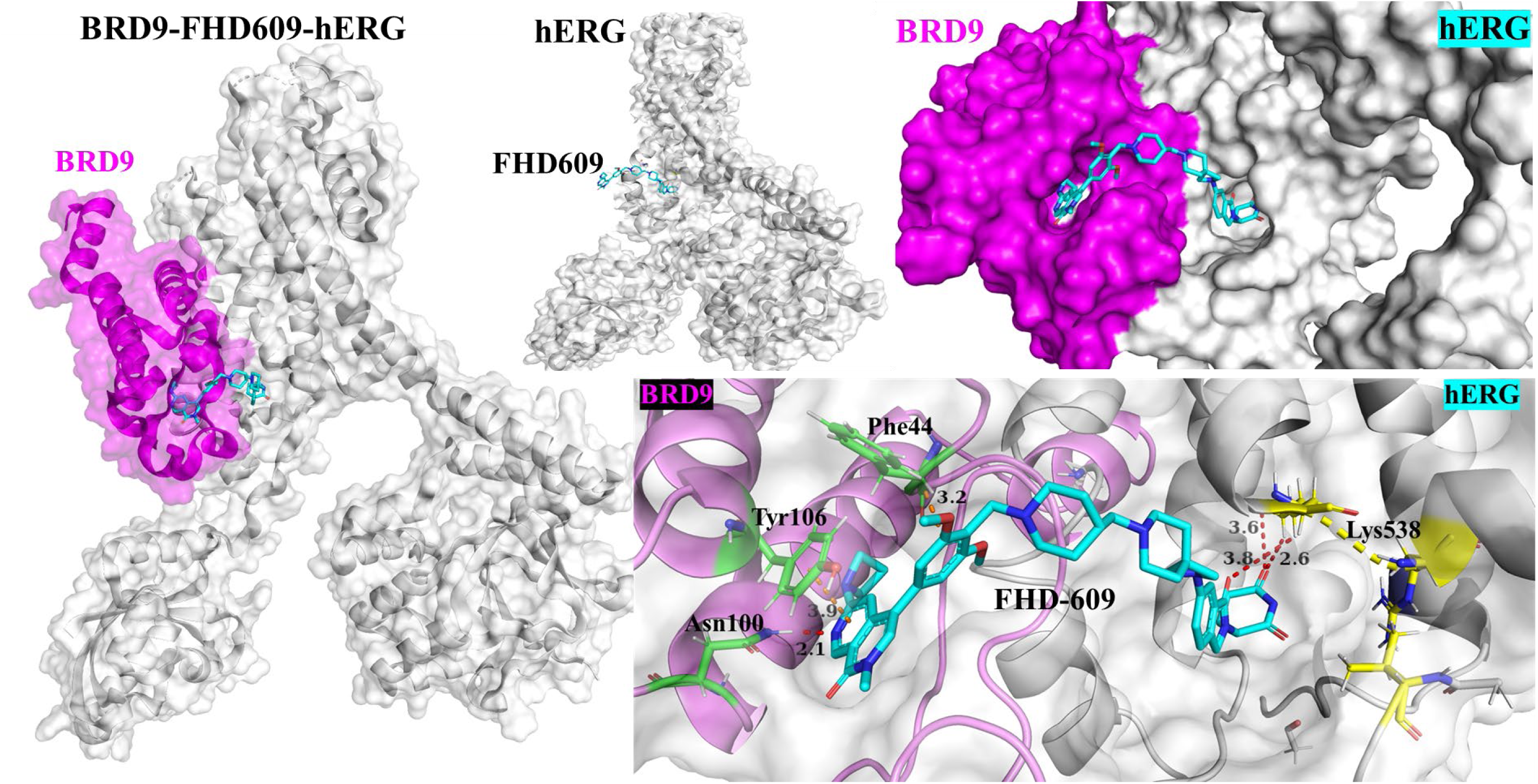
Molecular modeling and structural basis of the hERG-FHD609-BRD9 ternary complex. (A) Overview of the simulated ternary complex, showing BRD9 (pink), hERG (grey), and PROTAC FHD-609 (blue sticks). B) Surface skeleton with binary complex of FHD609-hERG. hERG showed with grey, and PROTAC FHD-609 showed in blue sticks. C) The interaction surface of BRD9(pink) and hERG(Grey). D) The binding interaction of FHD609 with BRD9 and hERG. FHD609 formed hydrogen bond(red dash)with residue Asn100 and *π* − *π* interaction(orange dash) with residue Tyr106 and Phe44 in BRD9 part, three hydrogen bond (red dash) with residue Lys538 in hERG part. All Docking poses and analysis were performed in Maestro 13.3 and further treated by PyMOL 2.5.4.(Original PDB for BRD9 and hERG was 6HM0 and 5VA1, respectively.)

Similar to FHD-609, CFT8634 adopts a highly analogous binding orientation within the hERG-BRD9 interface. The ternary complex simulation of BRD9-CFT8634-hERG (Figure 7A-C) highlights a critical anchoring role for Arg541and Lys538 of hERG, which forms sustained polar contacts with the degrader’s scaffold, alongside a prominent *π* − *π* stacking interaction between the central aromatic ring of CFT8634 and Tyr106 of BRD9. Furthermore, the model identifies an additional hydrogen bonding network involving Asn100, which effectively glues the POI to the hERG channel’s extracellular loops(Figure 7D). The emergence of these extensive neomorphic PPIs resulting in an estimated *ψ* value exceeding 100-fold. The structural alignment of both FHD-609 and CFT8634 in these simulations confirms that the IMiD-based PROTAC show potency to enlarge cardiotoxicity mediated by recruitment of POIs like BRD9. This structural Cooperativity explains how a molecule with a benign binary hERG (>30 μM) can be transformed into a potent functional blocker in native cardiomyocytes where BRD9 is moderately expressed, ultimately driving the observed QTc prolongation. Furthermore, docking score for the FHD609 (-11.97) is significantly higher than that of CFT8634 (-9.87), directly correlating with more clinical cardiotoxicity observed for FHD-609.

**Figure 7.**
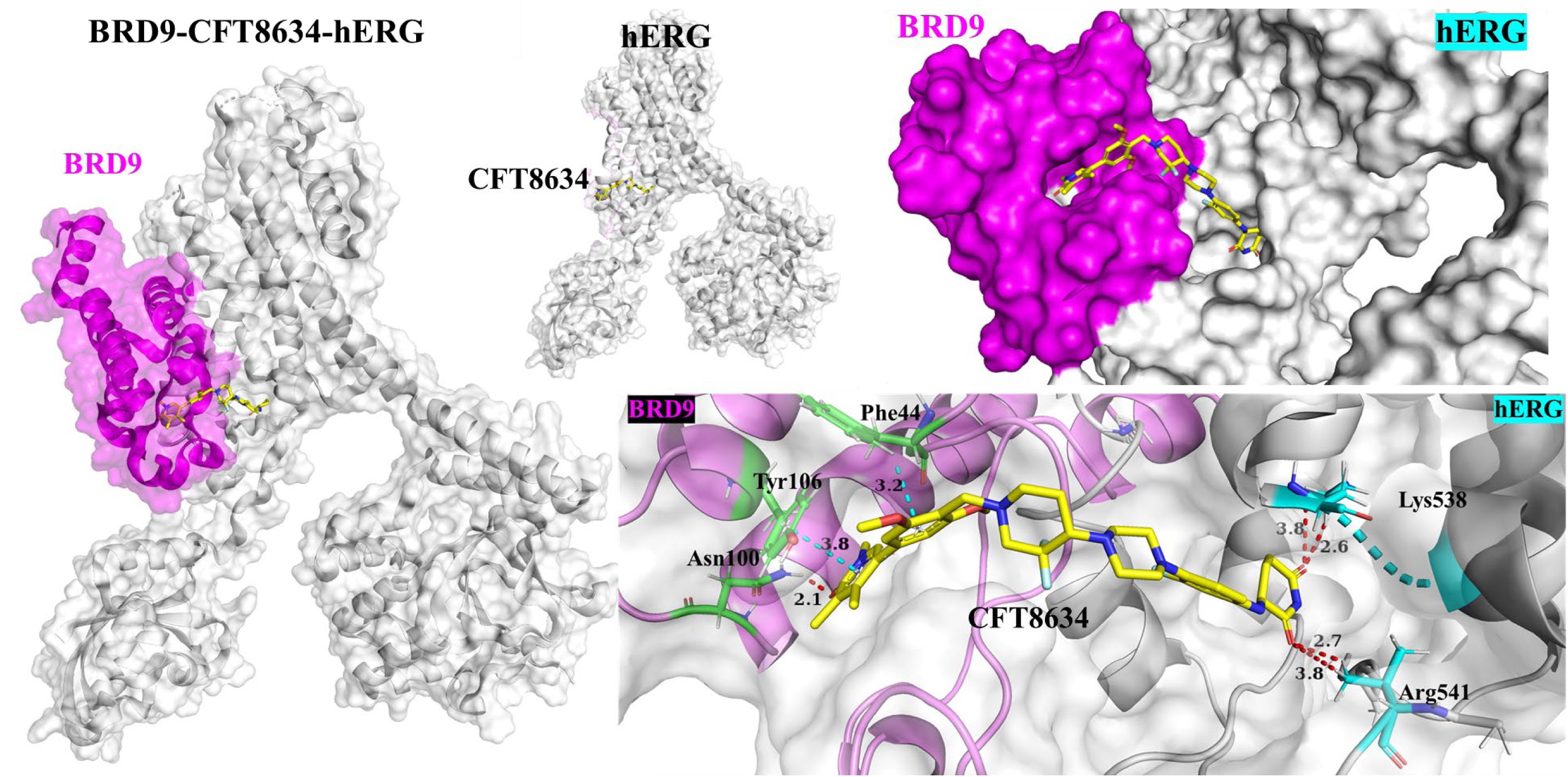
Molecular modeling and structural basis of the hERG-CFT8634-BRD9 ternary complex. (A) Overview of the simulated ternary complex, showing BRD9 (pink), hERG (grey), and PROTAC CFT8634 (yellow sticks). B) Surface skeleton with binary complex of CFT8634-hERG. hERG showed with grey, and PROTAC CFT8634 showed in yellow sticks. C) The interaction surface of BRD9(pink) and hERG(Grey). D) The binding interaction of CFT8634 with BRD9 and hERG. CFT8634 formed hydrogen bond (red dash) with residue Asn100 and *π* − *π* interaction (blue dash) with residue Tyr106 and Phe44 in BRD9 part, four hydrogen bond (red dash) with residue Lys538 and Arg 541 in hERG part. All Docking poses and analysis were performed in Maestro 13.3 and further treated by PyMOL 2.5.4. (Original PDB for BRD9 and hERG was 6HM0 and 5VA1, respectively.)

### hERG-HEK293 Unable Screening Ternary Complex Toxicity

A counterintuitive aspect of Cooperativity-driven toxicity is that weak-affinity off-targets, such as the hERG potassium channel, are particularly susceptible to functional amplification compared to strong binders. When a degrader exhibits high intrinsic affinity for hERG, toxicity manifests primarily through classical binary occupancy, which is readily detected in standard hERG patch-clamp assays (IC_50_ typically >10–30 µM for problematic degraders, as observed clinically). In contrast, weak binary interaction with hERG (high µM or undetectable) permits greater accumulation of free degrader and persistent productive binary complexes (e.g., POI–degrader). This increases the probabilistic sampling of ternary configurations involving hERG. If neomorphic protein–protein interactions (PPIs) between the POI and hERG provide substantial positive cooperativity (*α* or *ψ*≫1), the resulting ternary complex (POI–degrader–hERG) becomes unexpectedly stable, dramatically shifting the equilibrium toward depletion of free, functional hERG channels. Consequently, the apparent potency of channel blockade is enhanced far beyond the weak binary affinity, manifesting as profound QTc prolongation in vivo.

The hERG-HEK293 cell line, human embryonic kidney 293 cells stably transfected with the hERG potassium channel, remains the most widely adopted in vitro system globally for assessing hERG channel inhibition during cardiac safety screening in preclinical drug development. This preference stems from its ability to produce reliable, robust, and high-quality currents, extensive historical validation and broad adoption across the pharmaceutical industry, which facilitates direct comparability of results to the vast existing database of compounds with known QT-interval prolongation risks. However, standard hERG-HEK293 assays exhibit limitations in recapitulating the expression profile of proteins of interest (POIs) observed in native cardiomyocytes. Specifically, these recombinant systems often fail to express certain accessory proteins (POIs) that are present in primary cardiac cells.

This discrepancy manifests in two primary concerns: on the one hand, in the absence of specific POIs in the hERG-HEK293 model, assays may fail to detect signals indicative of ternary complex formation involving the test compound, the hERG channel, and the POI. On the other hand, differential POI expression between hERG-HEK293 cells and native cardiomyocytes can lead to discrepant preclinical findings, potentially yielding misleading results regarding hERG inhibition potency. Consequently, preclinical hERG inhibition data generated using standard hERG-HEK293 assays may diverge substantially from observed clinical QTc prolongation profiles. Such undetected risks, particularly those arising from ternary complex formation which contribute to the known limitations of conventional binary hERG assays in identifying certain cardiotoxic liabilities.

We propose that this mechanism underlies the observed discrepancies for specific targeted protein degraders, including the PROTAC CFT-8634, the molecular glue CC-90009, and E7070. For these compounds, preclinical hERG inhibition data typically fall within nominally safe ranges, yet clinical observations have revealed more pronounced QTc prolongation and associated cardiotoxicity than anticipated. This mismatch likely arises from the inadequacy of standard hERG-HEK293-based screening in capturing POI-dependent effects relevant to these modalities. Furthermore, even when standard hERG-HEK293 assays indicate hERG inhibition of PROTAC or molecular glue within a high-risk range, such results may not accurately reflect true clinical hERG blockade, owing to the aforementioned expression differences. To achieve a more accurate evaluation of clinical hERG inhibition risk for PROTAC, molecular glue, and related degrader modalities, the optimal methodological approach involves employing native cardiomyocyte-based models.

As ternary complex formation requires co-expression of the POI and hERG, we summarize QTc prolongation profiles of PROTAC and molecular glue with POI expression level in cardiomyocytes, listed in Table 2. It reveals a strongly positive correlation and fits well with our prediction. Degraders targeting high expressed cardiac POIs—such as BRD9 (moderate), GSPT1(High) and RBM39 (High) show serious QTc prolongation (FHD-609, CFT-8634, CC-90009). In contrast, those with low or absent cardiac POI expression exhibit mild or no signals.

**Table 2.** The statistic on expression level of POI for PROTACs and molecular glue combined with its QTc profile and.

| Target | PROTAC or molecular glue | Expression in Cardiomyocyte* | QTc profile | Predict risk** | Predict/Report alignment |
|---|---|---|---|---|---|
| GSPT1 | CC-90009, MRT-2359 | High | Serious | High | Yes |
| RBM39 | E7070 | High | Serious | High | Yes |
| IKZF2 | NVP-DKY709 | High | No report | High | / |
| SMARCA2 | PRT7732 | High | No report | High | / |
| STAT3 | KT-333 | High | No report | Low(VHL) | / |
| AR | BMS-986365,ARV-110,ARV-766,HRS-1358,GT-20029, AH-001, HP518,SHR-3591,AC-176 | Medium | Mild/Med. | Medium | Yes |
| EGFR(EGFR-L858R) | CFT-8919, HSK-40118 | Medium | No report | Medium | / |
| BRD4 | RNK-05047, MT-4561 | Medium | No report | Medium | / |
| BRD9 | CFT8634, FHD-609 | Medium | Serious | Med./High | Yes |
| BRAF(V600E) | CFT1946 | Medium | No report | Medium | / |
| KAT2A/2B | AUTX-703 | Medium | No report | Medium | / |
| MDM2, p53 | KT-253 | Medium | No report | Medium | / |
| ZBTB11/7A/WIZ | BMS-986470 | Medium | No report | Medium | / |
| IRAK4 | KT-474, BGB-45035, LT-002-158, KT-413 | Medium | Mild/Med. | Medium | Yes |
| pan-TRK | CG001419 | Low | No report | Low/Mild | / |
| BTK(BTK/IKZF) | BGB-16673,PRT3789,ABBV-101,AC-676,HSK-29116,NX-2127, NX-5948, UBX-303061 | Low | No report | Low/Mild | / |
| ER (ERα) | ARV-471,HRS-5041,AC-699, ARV-393,SIM-0270,AC-682, HP568 | low | Mild | Low/Mild | Yes |
| KRAS G12D | ASP-3082,ASP4396 | Low | No report | Low/Mild | / |
| KRAS G12C | RMC-6291 | Low | No report | Low/Mild | / |
| EZH2 | AXT-1003 | Low | No report | Low/Mild | / |
| CDK2/4/6 | NKT-3964, BTX-9341 | Low | No report | Low/Mild | / |
| BCL6(-XL) | DT-2216 | Low | Mild | Low/Mild | Yes |
| STAT6 | KT-621 | Low | Clean | Low/Mild | Yes |
| CBL-B | NX-1607 | Low | No report | Low/Mild | / |
| IKZF1/3 | NX-2127,CC-220,CC-92480, CC-99282,CFT7455 | Low | Mild | Low/Mild | Yes |
| LRRK2 | ARV-102,XL01126 | Low | clean | Low/Mild | Yes |

\*The expression level of each POI was quote from website https://www.proteinatlas.org/.
\*\*The predict risk referred to IMiDs-based PROTAC or molecular glue. VHL-based degraders were not included.

This pattern aligns with the proposed Toxicity-Enhancing Factor mechanism: high positive cooperativity amplifies weak binary hERG interactions into potent functional blockade only when the POI is sufficiently expressed in cardiomyocytes to enable stable ternary complex formation (POI–degrader–hERG). The lack of relevant POI would show more safety in QTc prolongation profile even if IMiDs were designed as a part of PROTAC.

### Strategies for Mitigating QTc Prolongation in PROTAC and Molecular Glue

Since the observed aberrant QTc interval prolongation arises from an unintended off-target interaction involving the formation of ternary complex POI–degrader–hERG. To attenuate this unanticipated cardiotoxic profile, We propose the following five strategies to modulate the ternary complex which was required to reduce the toxicity enhancement factor *ψ* (Ciulli’s α), particularly by diminishing favorable interactions at the protein–protein interface (PPI).

#### (i) Linker rigidification

Isothermal titration calorimetry (ITC) was used to dissect the complete thermodynamic cycle governing ternary complex formation. *Amit Vaish* et al ^78^, Holly Soutter’s group^79^ and Benjamin L. Ebert’s group ^80^ using ITC systematically detected the half circle of formation of ternary complex of VBC-Comp.1-SMARCA2/4, VHL-MZ1-BRD4^BD2^, CR8-DDB1-CDK12(cyclin K), respectively. The ITC data revealed that the flexible linker usually displayed a favorable enthalpy gain (Figure 8A PEG-linker -0.6kcal/mol). In contrast, when a PROTAC bearing a rigid linker is incurs conformational strain penalty and required to form a ternary complex, it must adopt a higher-energy conformation to simultaneously satisfy the geometric constraints imposed by both the protein of interest (POI) and the E3 ligase (or off-targets). For example, Figure 8B, 8C showed rigid linker could pay extra conformational strain penalty for +3.0 kcal/mol and +2.09 kcal/mol, respectively. Consequently, flexible linkers appear more effective to promoting higher Cooperativity in ternary complex formation.

**Figure 8.**
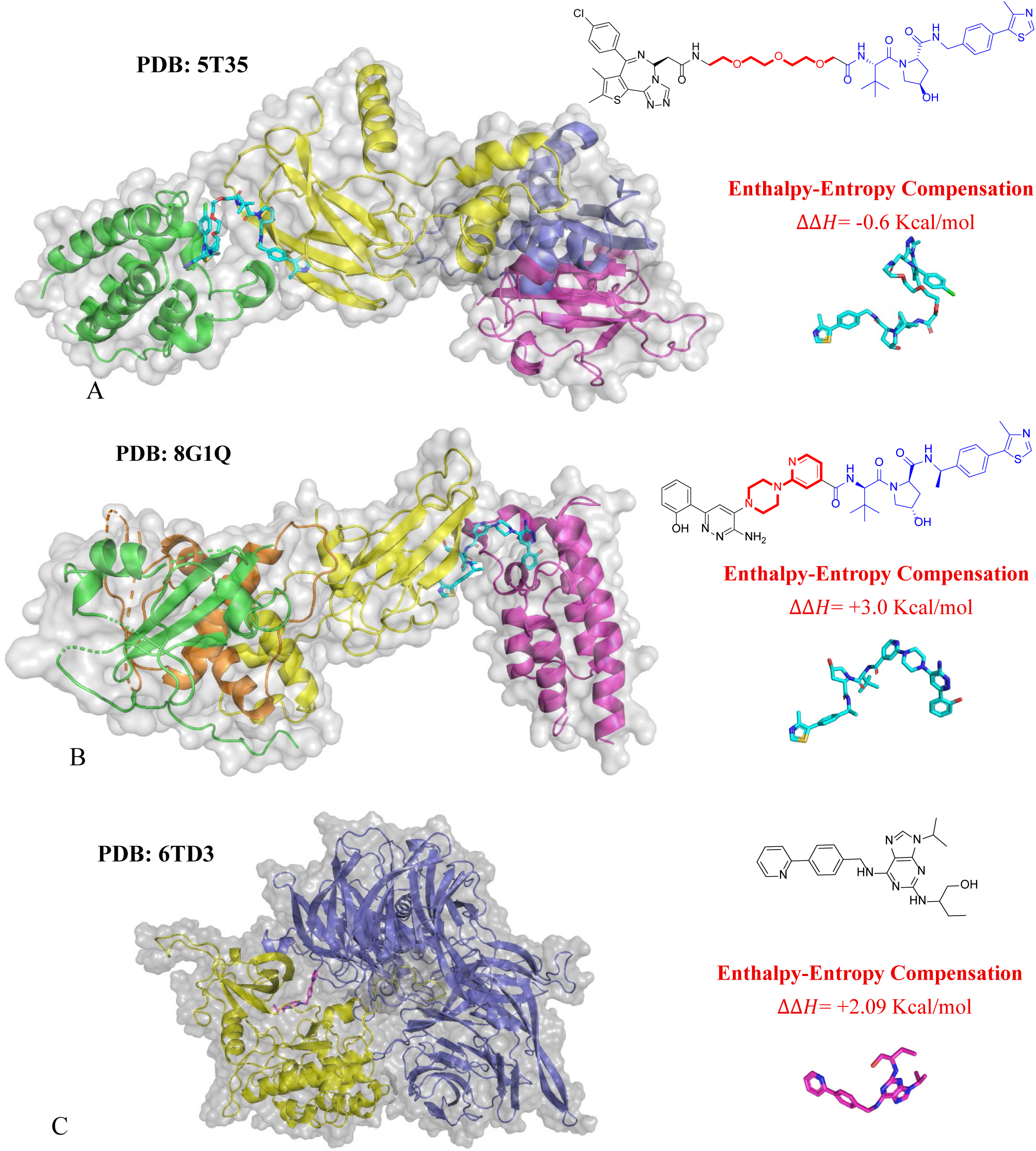
Bing poses of ternary complex of A)VBC-Comp.1-SMARCA2/4, B)VHL-MZ1-BRD4^BD2^, C)CR8-DDB1-CDK12(cyclin K), respectively. The enthalpy-entropy compensation means extra conformational strain penalty for -0.6 kcal/mol, +3.0 kcal/mol and +2.09 kcal/mol, respectively.

However, flexible linkers may enhance positive Cooperativity in ternary complex formation of POI, but this often decreases binding energetics for unfavorable off-target proteins or receptors, increased off-target interactions, and elevated risks of adverse effects and toxicity. In contrast, upon formation of the ternary complex, a rigid linker must compensate by paying a greater entropic penalty to achieve the precise geometric requirements of the productive complex. This strategy has been found in many cases improving selectivity compared to flexible analogs.^23,81–84^ For example, Alexandria M. Chan’s team^85^ took AT7519, a promiscuous, multi-kinase inhibitor that binds CDK2, CDK5, and CDK9, and coupled it to CRBN ligands using flexible versus rigid linkers. They found that introducing rigid linkers (e.g., in AMC-3-221) yielded highly selective degradation of CDK9 while completely abolishing degradation of CDK1, CDK2, and CDK5. The reduced toxicity phenomenon was confirmed by recent research for BTK-targeting PROTAC by Alex Zhavoronkov’s team who found that based on proteomics evidence, longer linker (more flexible) shows much toxic than shorter one (more rigid).^86^

#### ii) Steric shielding of undesired PPIs

During the formation of ternary complex, linker act as the key connector communicating both POI and ligase/off-target protein. Introducing a steric shield group inside the linker would selectively hinder formation of undesired PPI or tuning the binding affinity. Where the linker has branched structures—like side chains or trivalent (Y-shaped) cores could sterically hindered the restriction of side-chain and backbone fluctuations upon formation of the induced protein–protein interface, thus can improve selectivity, stability, or multi-targeting.

For example, Wang’s team utilized the PROTAC strategy targeting BDR4 degradation.^87^ Using a branch chain linker, compound BD9136 not only with high selectivity but also with high degradation activity towards BDR4 (DC_50_ = 1.2 nM). William Farnaby’s group^88^ designed VHL-recruiting PROTAC achieves degradation of SMARCA2. The linkers are branched into VHL ligand which helps form unique ternary complexes with distinct electrostatic interactions. As a result, they show high selectivity for degrading SMARCA2 over the closely related SMARCA4 with good microsomal stability.^89^ Xue et al. incorporated the DMNB group onto the amide nitrogen of dBET1 to obtain pc-PROTAC. This alteration reduced the binding affinity for BRD4 by more than 100-fold^90^ (Figure 9).These cases illustrate that introducing steric shield group in the linker can systematically tuning the binding affinity and the formation of PPI.

**Figure 9.**
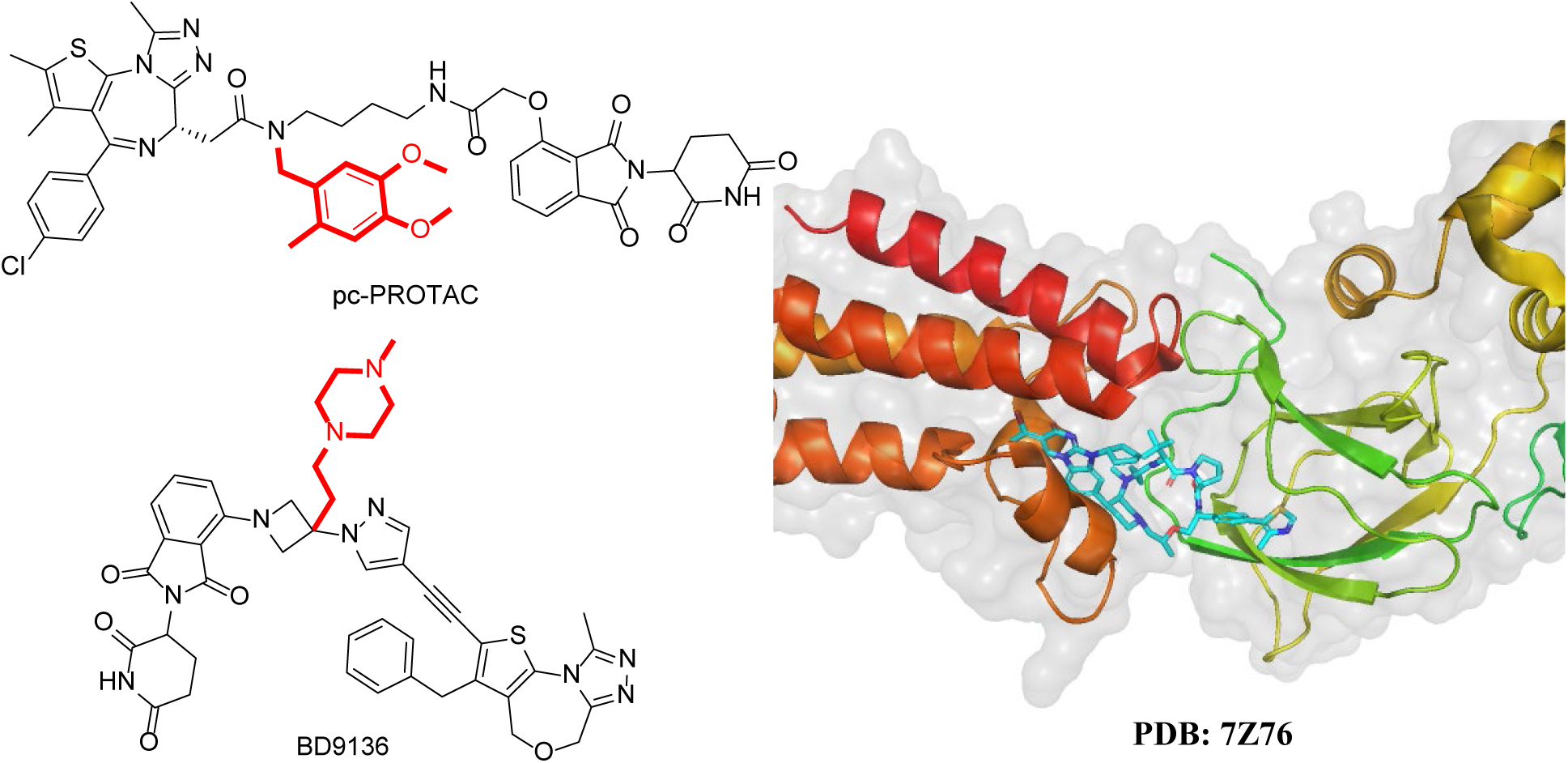
The left side was chemical structure of BD9136 and pc-PROTAC. Image on the right side was the binding pose of compound designed by William Farnaby’s group (PDB:7Z76).

#### (iii) E_3_-ligand/POI affinity tuning

Positive cooperativity in undesired ternary complexes (e.g., POI–degrader–hERG) is highly sensitive to the intrinsic affinities of the degrader for both the POI and the E3 ligase (or off-target). Systematic modulation of either the POI-warhead or E3-recruiting moiety can therefore selectively destabilize off-target ternary complexes without abolishing on-target degradation.

A landmark illustration of warhead affinity tuning is provided by Kozicka et al.^91^, who performed deep SAR on CDK12/13 inhibitors (CR8, SR-4835, and dinaciclib analogs). Minor structural alterations—such as shifting nitrogen positions in the purine scaffold, adding or removing aromatic substituents, or modifying peripheral R-groups—dramatically altered ternary complex stability with DDB1ΔB–CRBN. Certain analogs retained strong CDK12 binary binding but completely lost molecular glue activity, while others gained potent, selective cyclin K degradation. These changes directly modulated neomorphic PPI strength at the CDK12–DDB1 interface, proving that precise warhead tuning can abolish undesired cooperativity toward off-target proteins while preserving or enhancing on-target effects.

Similar principles apply to E3-ligand optimization. In 2025, Zapf and colleagues optimized next-generation CELMoDs (advanced IMiD-based molecular glue) using composite metrics such as CDP (cooperativity-driven potency) and LED (ligand efficiency for degradation) to balance degradation potency against excessive cooperativity.^92^ Subtle glutarimide modifications reduced extreme α values (>100-fold) observed with parent IMiDs, thereby lowering the risk of amplifying weak off-target interactions, including hERG blockade. Additional 2025 studies further validate this strategy. Jiang et al. reported scaffold optimization of molecular glue degraders targeting NIMA-related kinase 7 (NEK7), achieving markedly improved selectivity over off-target kinases through warhead affinity fine-tuning.^93^ Likewise, the discovery of PVTX-405—a highly selective IKZF2 molecular glue degrader (Nat Commun, 2025)—demonstrated that incremental E3-ligand modifications can enhance on-target cooperativity while suppressing undesired ternary complex formation.^94^

Collectively, these examples establish E3-ligand and POI-warhead affinity tuning as a powerful, predictable approach for selectively lowering toxicity-enhancing cooperativity with hERG and other cardiac off-targets, while maintaining therapeutic degradation efficacy.

#### (iv) E_3_ ligand full-replacement

We previously deduced that unexpected QTc prolongation associated with IMiDs-based molecular glue degraders arises primarily from off-target binding of the glutarimide (piperidine-2,6-dione) moiety to the central cavity of the hERG potassium channel, stabilized by weak interactions. Given the sensitivity of ternary complex stability and degradation efficiency to even minor modifications in the linker, warhead, or E3 ligase ligand, full replacing the IMiDs-based recruiter (which targets CRBN) with an alternative E3 ligase ligand should eliminate this hERG interaction and mitigate cardiotoxicity.

In 2025, a famous scientists’ team led by Nathanael S. Gray introduced ZZ7, a molecular glue degrader that selectively targets and degrades BRD9—a key subunit of the SWI/SNF chromatin remodeling complex—in synovial sarcoma cells, while sparing cardiomyocytes.^95^ ZZ7 achieves this tissue selectivity by forming a reversible covalent bond with DCAF16 at Cys178, an E3 ubiquitin ligase overexpressed in synovial sarcoma cells but lowly expressed in human iPSC-derived cardiomyocytes, exploiting a previously untapped cysteine residue. This advance demonstrates the potential for innovative, disease- and tissue-selective precision therapies in cancers with elevated DCAF16 expression.

Although Gray and his colleagues attributed the lack of cardiotoxicity in ZZ7 to the avoidance of BRD9 degradation in cardiomyocytes (due to low DCAF16 levels), a mechanism distinct from our hERG-based explanation, their successful switch from an IMiDs-based recruiter to a none IMiDs-based DCAF16-targeted ligand (Figure 10), effectively eliminates the IMiDs-moiety responsible for hERG binding. This outcome aligns perfectly with our theory, validating the strategy of replacing IMiDs-derived E3 ligands to reduce QTc prolongation risk.

**Figure 10.**
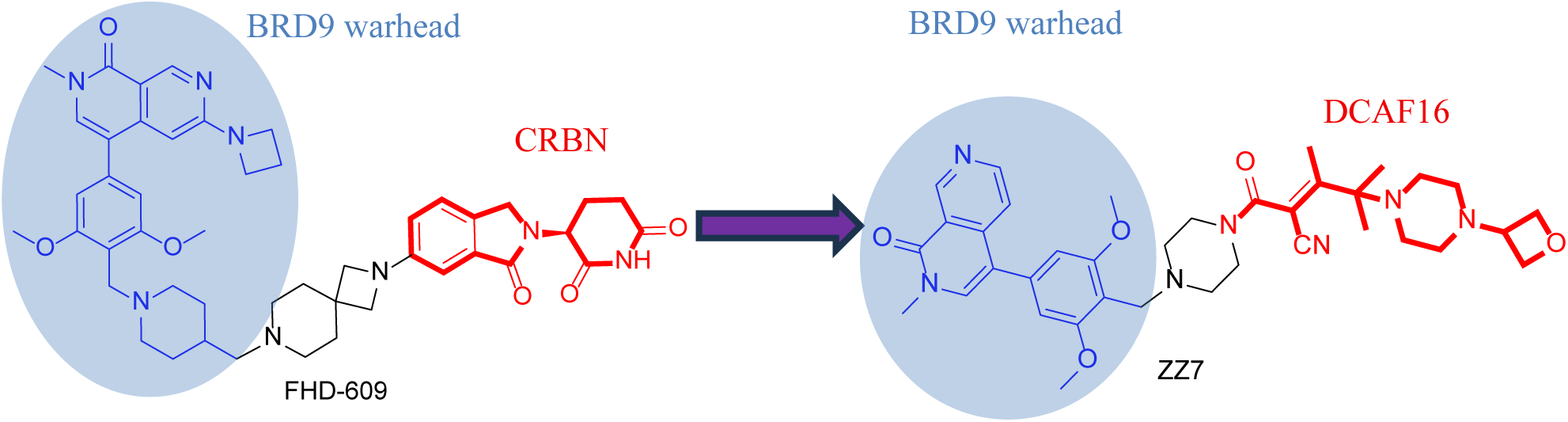
The design strategy of full replacement of E3 ligands—IMiDs-based ligand to DCAF16 ligand.

#### (v) pro-drug protective design

Prodrug strategies mask the active degrader, rendering it incapable of forming productive binary or ternary complexes until selectively unmasked by tumor-specific stimuli. This prevents off-target interactions, such as weak glutarimide–hERG binding in cardiomyocytes, thereby mitigating cooperativity-driven QTc prolongation.

A foundational example is the Nitro-reductase (NTR)-responsive PROTAC platform developed by Shi et al.^96^ Hypoxia, a hallmark of solid tumors, elevates NTR expression, enabling selective activation. By caging the VHL E3 ligase ligand with a nitro-containing trigger (e.g., 4-nitrobenzyl), the prodrug remains inactive in normal tissues. Upon NTR-mediated reduction in hypoxic tumors, the cage is cleaved, releasing the active EGFR-targeted PROTAC to induce potent, tumor-selective degradation. This approach demonstrated efficient EGFR degradation only under hypoxia, establishing a generalizable framework for NTR-controlled PROTAC.

Building on this, more sophisticated dual-stimuli systems have emerged. Ouyang et al. introduced “Dual-Action-Only” AND-logic gated PROTAC, ^97^ requiring concurrent presence of two endogenous triggers (e.g., hypoxia/NTR plus another pathological signal) to liberate the active degrader. This added layer of specificity further minimizes off-site activation, offering enhanced safety for proximity-inducing therapeutics. Complementary approaches include photocaged PROTAC^90^ for spatiotemporal control and folate-caged variants for receptor-mediated tumor uptake (Figure 11).

**Figure 11.**
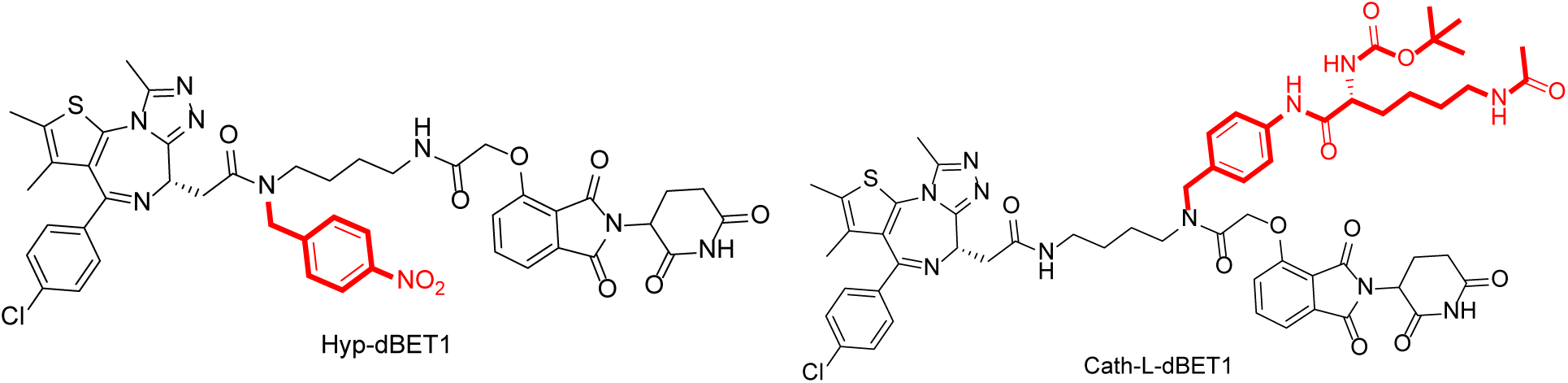
The chemical structure of prodrug design for NTR-controlled PROTAC.

Collectively, these prodrug designs, particularly NTR/hypoxia-responsive ones, provide a mature, versatile toolkit to confining degradation to diseased tissue, directly addressing Cooperativity-amplified liabilities like hERG blockade while preserving on-target potency.

### Risks for Applying Modulation Strategies

While the induced protein–protein interfaces in PROTAC and molecular glue ternary complexes provide the essential positive cooperativity for potent target degradation, they are inherently fragile and highly sensitive to perturbation. Because the artificially-induced neomorphic interface does not exist in nature and evolution didn’t harden it against off-targets or mutations. These neomorphic interfaces are typically shallow, modular, and driven by modest energetic contributions. The true positive cooperativity is modest (0 to -4 kcal/mol from water release and conformational restriction) which arises predominantly from an entropic contribution associated with the restriction of conformational flexibility (side-chain and backbone fluctuations) upon formation of the induced protein–protein interface and within intramolecular domains of the complex. That’s enough for potent on-target degradation when superimposed on high-affinity binaries but also means small perturbations can abolish it—rendering them vulnerable to even minor structural modifications. A single substituent shift, altered linker rigidity, or change in E3 recruiter can dramatically weaken—or unintentionally strengthen—an undesired neo-PPI, leading to loss of on-target potency or amplification of off-target effects. Consequently, each proposed mitigation strategy for reducing undesired cooperativity (e.g., with hERG) carries intrinsic risks:

i. linker rigidification may impose enthalpic strain that compromises on-target ternary stability or even eliminate the degradation potency, as illustrated in recent work of Ciulli’s team^98^.
ii. steric shielding could improve selectivity but risks occluding productive interfaces and decreasing degradation potency.^99,100^
iii. E3-ligand/POI affinity tuning could improve selectivity to diminish off-target related toxicity but potentially reduce recruitment efficiency.^101,102^
iv. full E3-ligand replacement may avoid IMiDs-based ligand related off-target toxicity but also probably alter POI selectivity or introduce new off-target liabilities.
v. prodrug design was a smart, mature strategy to mask the potent cardiotoxicity, but it can decrease its oral bioavailability and prolong the therapeutic window in unpredictable ways.^103^ Thus, every strategy must be pursued with rigorous, iterative structural and functional validation—failure to achieve the desired balance is inevitable in early iterations, underscoring the need for careful, physics-guided optimization rather than broad empirical screening.

## CONCLUSION

The dose-limiting QTc prolongation observed in certain PROTAC, and molecular glue degraders suspiciously arises from high positive cooperativity in unintended ternary complexes involving the degrader, an abundantly expressed cardiac POI, and the hERG channel. This Toxicity-Enhancing Factor *ψ* (Ciulli’s α) amplifies weak binary hERG interactions into potent functional blockade, explaining why preclinical assays fail to predict clinical cardiotoxicity despite safe binary IC_50_ values. IMiD-based degraders are particularly susceptible, with molecular glues exhibiting even greater risk due to more frequent extreme Cooperativity (>100-fold).

We propose five medicinal chemistry strategies to selectively reduce undesired cooperativity with hERG: (i) linker rigidification, (ii) steric shielding of off-target PPIs, (iii) E3-ligand/POI affinity tuning, (iv) E3-ligand replacement, and (v) prodrug-based protective design. By incorporating early cooperativity assessment and structure-guided optimization, next-generation proximity-inducing therapeutics can achieve potent on-target degradation while minimizing cooperativity-driven off-target cardiotoxicity, thereby widening therapeutic windows and advancing clinical success.

## DATA AND SOFTWARE AVAILABILITY STATEMENT

The authors confirm that the data supporting the findings of this study are available within the supplementary materials.

### CONFLICTS OF INTERESTS

The authors declare no competing interests.

## FUNDING

There is no funding support.

## DECLARATION ON THE USE OF GENERATIVE AI

We gratefully acknowledge Grok (xAI) for valuable assistance in English language polishing and structural organization that helped refine the concepts presented in this work. The corresponding author Xuan Cao takes full responsibility for the content of the publication.

## ACKNOWLEDGEMENTS

The corresponding author Xuan Cao gratefully acknowledges the financial aid from his tutor, professor Yan He in Tsinghua University and the opening fund of The State Key Laboratory of Bioorganic Phosphorus Chemistry & Chemical Biology in Tsinghua University. The authors also gratefully appreciate the financial aid from the opening fund of the State Key Laboratory of Chemo/Biosensing and Chemometrics in Hunan University.

Additionally, the corresponding author thanks the University of California Riverside for hosting during a research visit that contributed to the conceptual development of this work.

The authors thanks for the open access of database PROTAC-DB 3.0, MolGlueDB and free website https://www.proteinatlas.org/.

## TOC

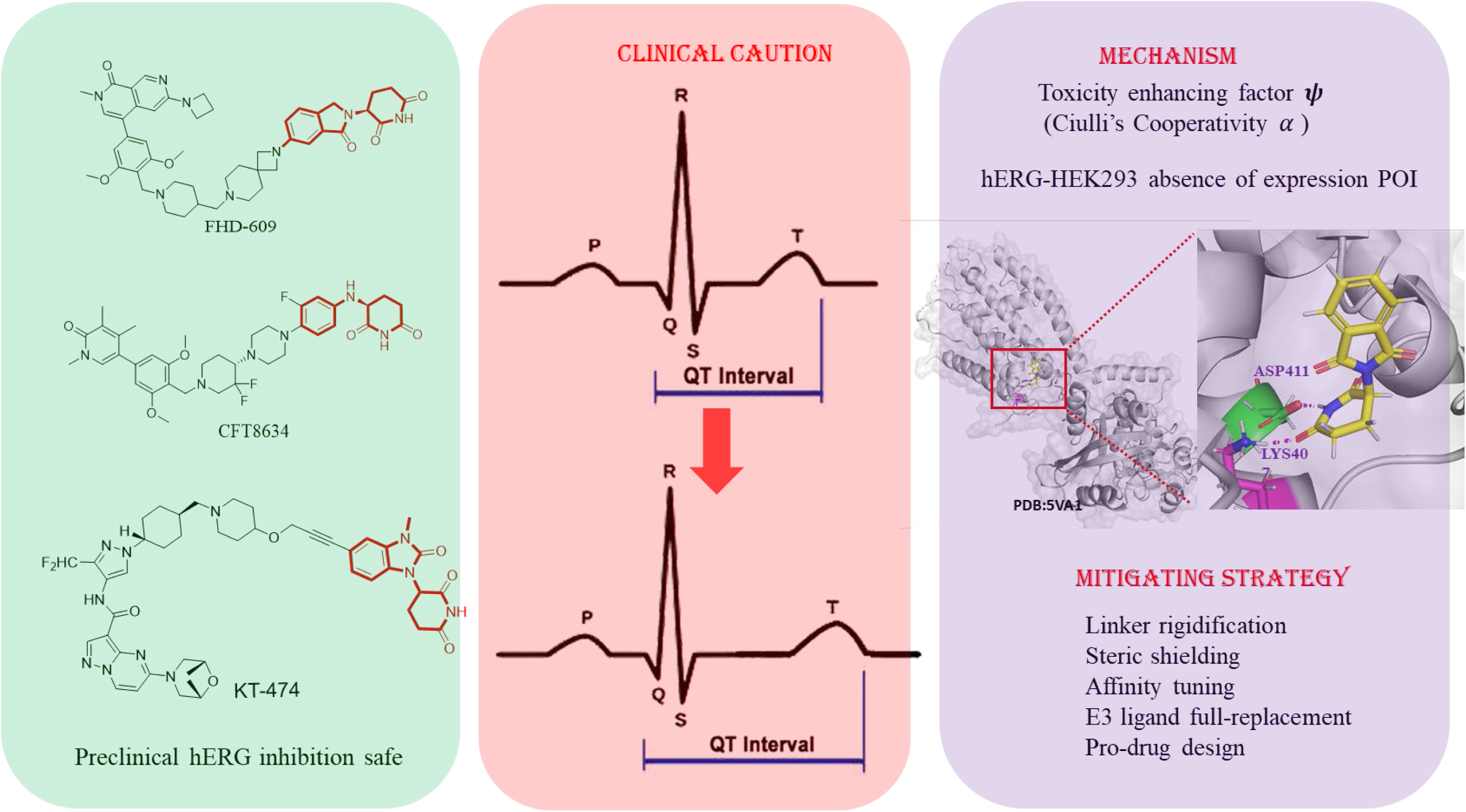

## Notes

### Competing Interest Statement

The authors have declared no competing interest.

