## supplemental table and figure for "Five strategies for Mitigating Clinical Abnormal QTc Prolongation Profile of PROTAC and Molecular Glues by Cooperativity Tuning"

E-mail addresses: caoxuancx@gmail.com (Dr. X. Cao).

[‡]the authors contribute equally to this work.

### TABLE OF CONTENT


Table S1. List of toxicity gaining factor $\boldsymbol{\psi}$(POI) and $\boldsymbol{\psi}$($E_3$ ligase) from Database……..…. .S3

Table S2. The statistic on toxicity enhancing factor $\psi$ of Molecular Glue.…….........……..S11

Table S1. List of toxicity gaining factor $\boldsymbol{\psi}$(POI) and $\boldsymbol{\psi}$($E_3$ ligase) from database.

| ID | Structure | $K_a$ (nM) | $K_b$ (nM) | $K_d$ (nM) | $\boldsymbol{\psi}$ (POI) | $\boldsymbol{\psi}$ ($E_3$ ligase) | Quote from |
| --- | --- | --- | --- | --- | --- | --- | --- |
| 2892 | 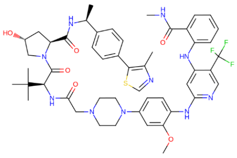 | 1.58 | 1000 | 1.26 | 1.25 | 793 | Angew Chem Int Edit. 2021, 60(43): 23327-23334 |
| 2888 | 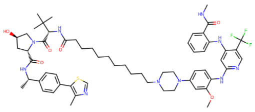 | 7.94 | 1995.3 | 2 | 3.97 | 997.65 | Angew Chem Int Edit. 2021, 60(43): 23327-23334 |
| 2887 | 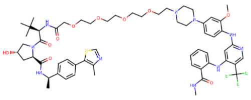 | 0.63 | 316.2 | 5.01 | 0.13 | 63.2 | Angew Chem Int Edit. 2021, 60(43): 23327-23334 |
| 2890 | 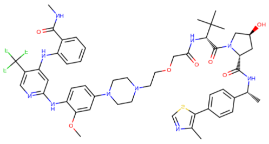 | 1 | 794.3 | 6.31 | 0.16 | 125.8 | Angew Chem Int Edit. 2021, 60(43): 23327-23334 |
| 2889 | 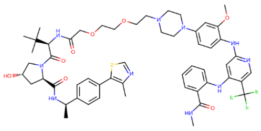 | 1 | 501.2 | 7.94 | 0.13 | 63.1 | Angew Chem Int Edit. 2021, 60(43): 23327-23334 |
| 2891 | 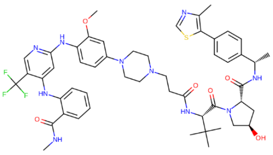 | 1.26 | 1258.9 | 10 | 0.12 | 125.9 | Angew Chem Int Edit. 2021, 60(43): 23327-23334 |
| 797 | 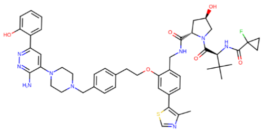 | 550 | 100 | 28 | 19.6 | 3.6 | Nat Chem Biol. 2019, 15(7):672-680 |
| 798 | 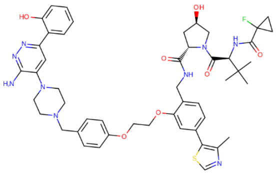 | 504 | 250 | 42 | 12 | 5.95 | Nat Chem Biol. 2019, 15(7):672-680 |
| 796 | 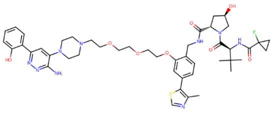 | 1500 | 234 | 220 | 6.8 | 1.06 | Nat Chem Biol. 2019, 15(7):672-680 |
| 1649 | 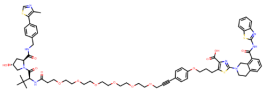 | 0.6 | 190 | 290 | 0.002 | 0.65 | ACS Chem Biol. 2020, 15(9):2316-2323 |
| 1099 | 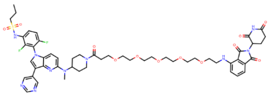 | 25 | 850 | 2170 | 0.011 | 0.39 | Nat Chem Biol. 2020, 16(11):1170-1178 |

| ID | Structure | $K_a$ (nM) | $K_b$ (nM) | $K_d$ (nM) | $\boldsymbol{\psi}$ (POI) | $\boldsymbol{\psi}$ (E3 ligase) | Quote from |
|---|---|---|---|---|---|---|---|
| 2050 | 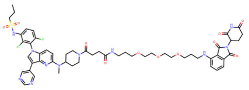 | 82 | 1010 | 2460 | 0.03 | 0.41 | Nat Chem Biol. 2020, 16(11):1170-1178 |
| 1098 | 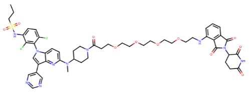 | 12 | 900 | 2570 | 0.0046 | 0.35 | Nat Chem Biol. 2020, 16(11):1170-1178 |
| 2049 | 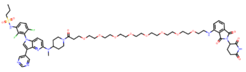 | 85 | 1070 | 2980 | 0.028 | 0.36 | Nat Chem Biol. 2020, 16(11):1170-1178 |
| 2048 | 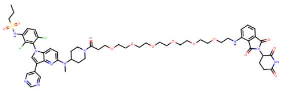 | 83 | 1180 | 3040 | 0.022 | 0.388 | Nat Chem Biol. 2020, 16(11):1170-1178 |
| 1081 | 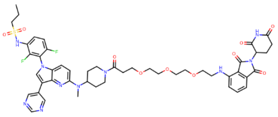 | 65 | 1520 | 3750 | 0.017 | 0.405 | Nat Chem Biol. 2020, 16(11):1170-1178 |
| 339 | 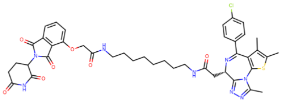 | \ | 800 | 1800/4100 | \ | 0.44 | Nat Chem Biol. 2018, 14(7):706-714 |
| 796 | 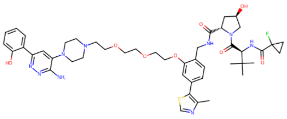 | 2400/600 SMARCA2 | 234/98 | 205/120 | 11.7/5 | 1.14/0.81 | Nat Chem Biol. 2019, 15(7):672-680 |
| 796 | 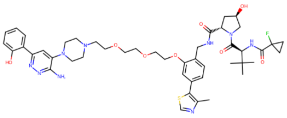 | 3000/1300 SMARCA4 | 234/98 | 230/330 | 13/3.9 | 1.02/0.29 | Nat Chem Biol. 2019, 15(7):672-680 |
| 798 | 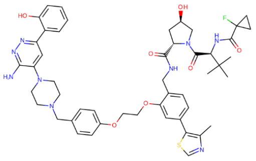 | 770/700 SMARCA2 | 250 | 26/730 | 29.6/0.96 | 9.6/0.34 | Nat Chem Biol. 2019, 15(7):672-680 |
| 798 | 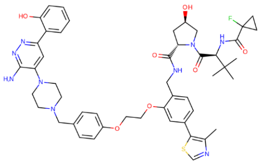 | 560/670 SMARCA4 | 250 | 51/720 | 10.9/0.93 | 4.9/0.35 | Nat Chem Biol. 2019, 15(7):672-680 |
| 797 | 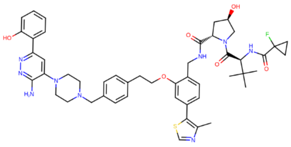 | 790/680 SMARCA2 | 100 | 45/120 | 17.5/5.67 | 2.2/0.83 | Nat Chem Biol. 2019, 15(7):672-680 |

| ID | Structure | $K_a$ (nM) | $K_b$ (nM) | $K_d$ (nM) | $\boldsymbol{\psi}$ (POI) | $\boldsymbol{\psi}$ (E3 ligase) | Quote from |
|---|---|---|---|---|---|---|---|
| 797 | 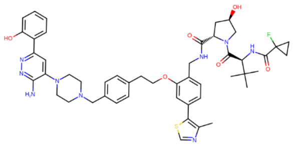 | 990/960 SMARCA4 | 100 | 76/240 | 13.02/4 | 1.31/0.42 | Nat Chem Biol. 2019, 15(7):672-680 |
| 1 | 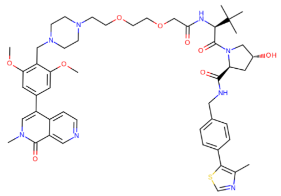 | 15 | 33/24 | 73/98 | 0.2/0.15 | 0.45/0.24 | J Med Chem. 2019, 62(2):699-726 |
| 2389 | 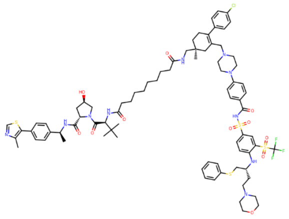 | 2.75 | \ | 0.64 | 4.3 | \ | J Med Chem. 2021, 64(19):14230-14246 |
| 2390 | 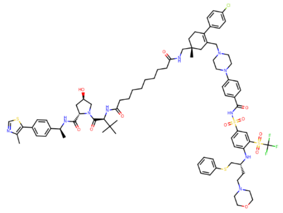 | 2.59 | \ | 0.65 | 3.98 | \ | J Med Chem. 2021, 64(19):14230-14246 |
| 1535 | 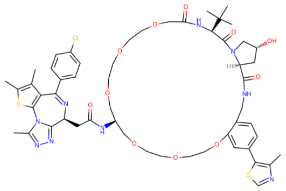 | 180 | 47 | 2 | 90 | 23.5 | Angew Chem Int Ed Engl. 2020,59(4):1727-1734 |
| 2339 | 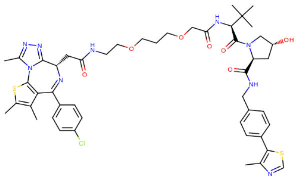 | \ | 66 | 3 | \ | 22 | J Med Chem. 2021, 64(17):12831-12854 |
| 2338 | 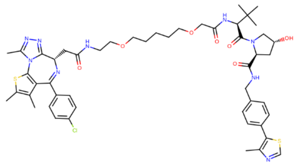 | \ | 98 | 3.7 | \ | 26.5 | J Med Chem. 2021, 64(17):12831-12854 |
| 2630 | 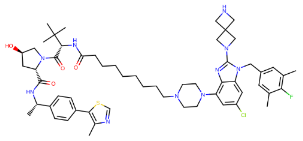 | \ | 56 | 3.7 | \ | 15.1 | J Med Chem. 2022, 655:3923-3942 |

| ID | Structure | $K_a$ (nM) | $K_b$ (nM) | $K_d$ (nM) | $\boldsymbol{\psi}$ (POI) | $\boldsymbol{\psi}$ (E3 ligase) | Quote from |
| --- | --- | --- | --- | --- | --- | --- | --- |
| 3150 | 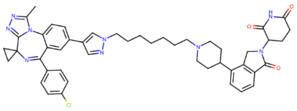 | 58 | 2100 | 4 | 14.5 | 525 | ACS Chem Biol. 2021 16(11):2228-2243 |
| 2340 | 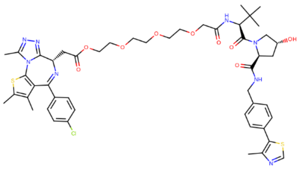 | \ | 248 | 6.4 | \ | 38.75 | J Med Chem. 2021 64(17):12831-12854 |
| 2341 | 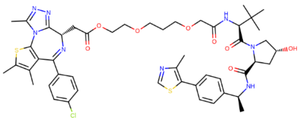 | \ | 63 | 7.3 | \ | 8.63 | J Med Chem. 2021 64(17):12831-12854 |
| 4242 | 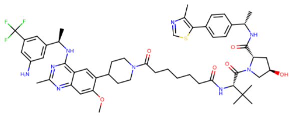 | 93 | \ | 8.3 | 11.2 | \ | J Med Chem. 2023, 666:4197-4214 |
| 335 | 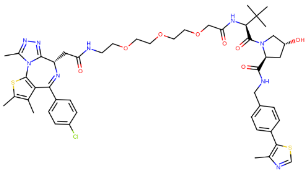 | 26 | 69 | 9 | 2.89 | 7.67 | J Med Chem. 2018, 61(2):504-513 |
| 336 | 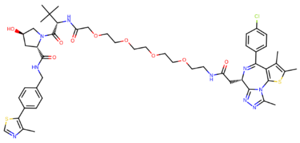 | 27 | 73 | 15 | 1.8 | 4.87 | J Med Chem. 2018, 61(2):504-513 |
| 4251 | 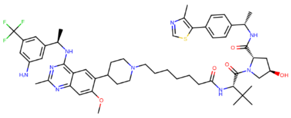 | 44.2 | \ | 16.3 | 2.71 | \ | J Med Chem. 2023, 666:4197-4214 |
| 4247 | 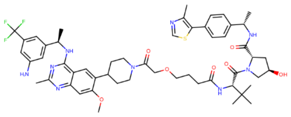 | 155 | \ | 17.4 | 8.91 | \ | J Med Chem. 2023, 666:4197-4214 |
| 2342 | 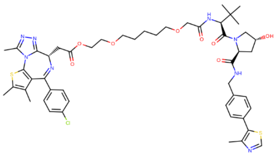 | \ | 236 | 18 | \ | 13.11 | J Med Chem. 2021 64(17):12831-12854 |
| 713 | 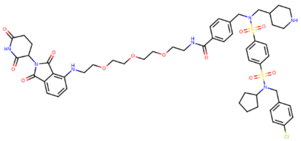 | 27 | \ | 18.4 | 1.47 | \ | Angew Chem Int Ed Engl. 2020, 59(14):5595-5601 |

| ID | Structure | $K_a$ (nM) | $K_b$ (nM) | $K_d$ (nM) | $\boldsymbol{\psi}$ (POI) | $\boldsymbol{\psi}$ (E3 ligase) | Quote from |
|---|---|---|---|---|---|---|---|
| 2343 | 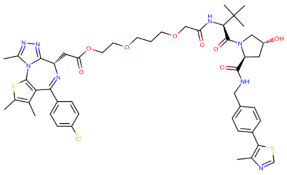 | \ | 143 | 21 | **** | 6.81 | J Med Chem. 2021 64(17):12831-12854 |
| 229 | 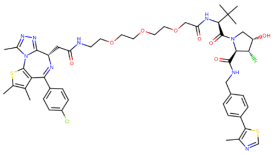 | 28 | 249 | 26 | 1.09 | 9.58 | J Am Chem Soc. 2018, 140(29):9299-9313 |
| 1654 | 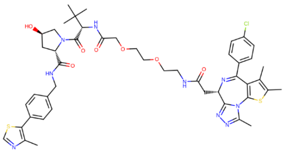 | 17 | 147 | 26 | 0.65 | 5.65 | J Med Chem. 2018, 61(2):504-513 |
| 712 | 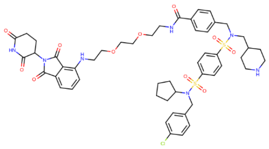 | 14.8 | \ | 26.6 | 0.56 | \ | Angew Chem Int Ed Engl. 2020, 59(14):5595-5601 |
| 4241 | 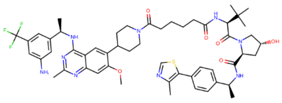 | 75.7 | \ | 26.7 | 2.84 | \ | J Med Chem. 2023, 66(6):4197-4214 |
| 4243 | 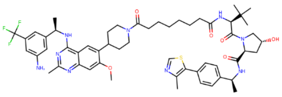 | 78.6 | \ | 27.1 | 2.9 | \ | J Med Chem. 2023, 66(6):4197-4214 |
| 4249 | 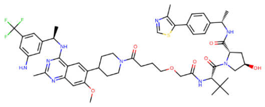 | 63.5 | \ | 27.8 | 2.28 | | J Med Chem. 2023, 66(6):4197-4214 |
| 339 | 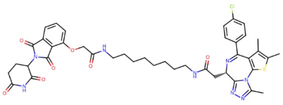 | 46 | 264 | 33 | 1.39 | 8 | ACS Chem Biol. 2021, 16(11):2228-2243 |
| 4248 | 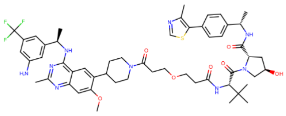 | 95.4 | \ | 33.6 | 2.84 | \ | J Med Chem. 2023, 66(6):4197-4214 |
| 230 | 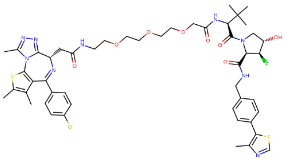 | 32 | 603 | 42 | 0.76 | 14.3 | J Am Chem Soc. 2018, 140(29):9299-9313 |
| 3255 | 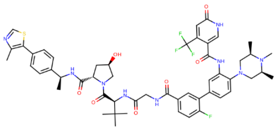 | 63 | 140 | 52 | 1.21 | 2.69 | Sci Transl Med. 2021, 13613:eabj1578 |

| ID | Structure | $K_a$ (nM) | $K_b$ (nM) | $K_d$ (nM) | $\boldsymbol{\psi}$ (POI) | $\boldsymbol{\psi}$ (E3 ligase) | Quote from |
|---|---|---|---|---|---|---|---|
| 5634 | 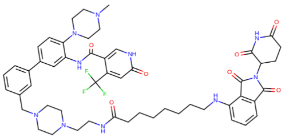 | 125 | 14800 | 63.7 | 1.99 | 232.3 | Oncogene. 2022, 41(24):3328-3340 |
| 229 | 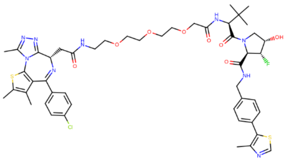 | 97 | 249 | 64 | 1.52 | 3.89 | J Am Chem Soc. 2018, 140(29):9299-9313 |
| 1535 | 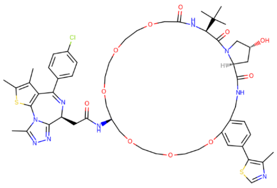 | 743 | 47 | 70 | 10.61 | 0.67 | Angew Chem Int Ed Engl. 2020, 59(4):1727-1734 |
| 714 | 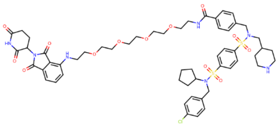 | 64.3 | \ | 92.9 | | \ | Angew Chem Int Ed Engl. 2020, 59(14):5595-5601 |
| 2044 | 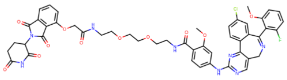 | 375 | 6880 | 183 | 2.05 | 37.59 | Nat Chem Biol. 2020, 16(11):1179-1188 |
| 1653 | 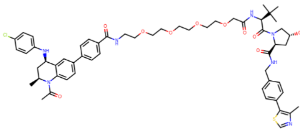 | \ | 69 | 185 | \ | 0.37 | ACS Chem Biol. 2019, 14(3):361-368 |
| 1652 | 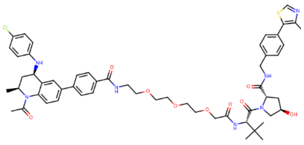 | 4 | 105 | 228 | 0.017 | 0.46 | ACS Chem Biol. 2019, 14(3):361-368 |
| 3254 | 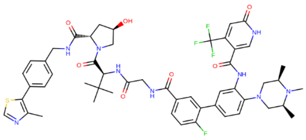 | 122 | 534 | 232 | 0.526 | 2.30 | J Med Chem. 2023 66(23):16168-16186 |
| 2067 | 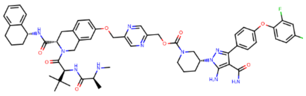 | 692 | \ | 262 | 2.64 | \ | Nat Chem Biol. 2021, 17(2):152-160 |
| 185 | 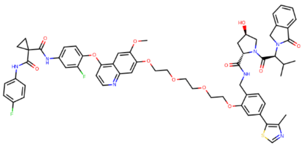 | 550 | 3500 | 436 | 1.26 | 8.03 | Nat Commun. 2019, 10(1):131 |

| ID | Structure | $K_a$ (nM) | $K_b$ (nM) | $K_d$ (nM) | $\boldsymbol{\psi}$ (POI) | $\boldsymbol{\psi}$ (E3 ligase) | Quote from |
| --- | --- | --- | --- | --- | --- | --- | --- |
| 1651 | 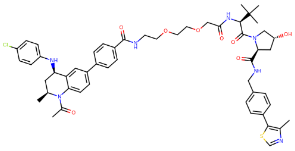 | \ | 104 | 465 | \ | 0.22 | ACS Chem Biol. 2019, 14(3):361-368 |
| 221 | 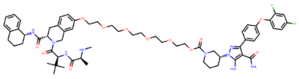 | 259 | 7 | 474 | 0.55 | 0.015 | Nat Chem Biol. 2021, 17(2):152-160 |
| 230 | 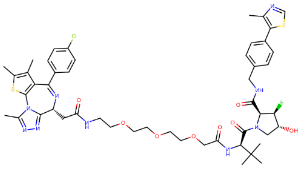 | 111 | 603 | 500 | 0.222 | 1.206 | J Am Chem Soc. 2018, 140(29):9299-9313 |
| 3245 | 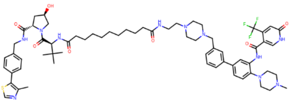 | 120 | 870 | 520 | 0.23 | 1.67 | Sci Transl Med. 2021, 13613:eabj1578 |
| 1651 | 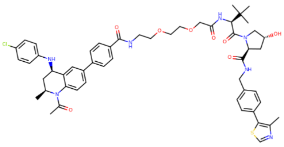 | 3 | 116 | 781 | 0.004 | 0.15 | J Med Chem. 2018, 61(2):504-513 |
| 184 | 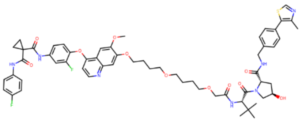 | 500 | 5000 | 1200 | 0.416 | 4.167 | Nat Commun. 2019, 10(1):131 |
| 335 | 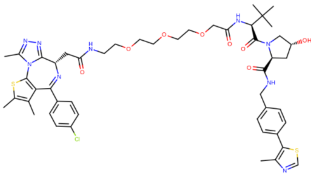 | \ | 29 | 12/8 | \ | 2.42/3.65 | ACS Chem Biol. 2019, 14(3):361-368 |
| 1653 | 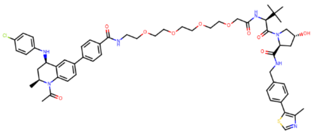 | 39/11 | 109 | 152/434 | 0.256/0.025 | 0.717/0.251 | J Med Chem. 2018, 61(2):504-513 |
| 335 | 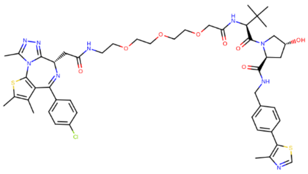 | 21/13 | 66 | 19/7 | 1.1/1.85 | 3.47/9.43 | Nat Chem Biol. 2017, 13(5):514-521 |
| 1653 | 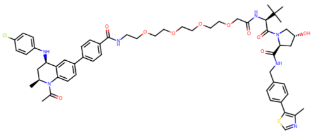 | 39/8 | 109 | 221/183 | 0.17/0.04 | 0.49/0.59 | J Med Chem. 2018, 61(2):504-513 |

| ID | Structure | $K_a$ (nM) | $K_b$ (nM) | $K_d$ (nM) | $\boldsymbol{\psi}$ (POI) | $\boldsymbol{\psi}$ (E3 ligase) | Quote from |
|---|---|---|---|---|---|---|---|
| 335 | 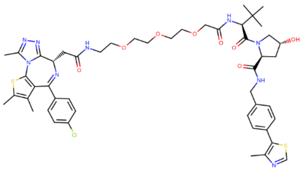 | \ | 29 | 23/0.9 | \ | 1.26/32.2 | Nat Chem Biol. 2017, 13(5):514-521 |
| 335 | 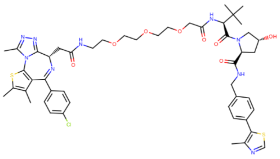 | 62/60 | 66 | 24/28 | 2.58/2.14 | 2.75/2.36 | Nat Chem Biol. 2017, 13(5):514-521 |
| 335 | 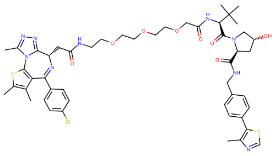 | 39/15 | 66 | 28/3.7 | 1.39/4.05 | 2.36/17.8 | Nat Chem Biol. 2017, 13(5):514-521 |
| 335 | 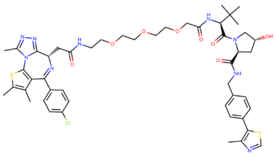 | 62/60 | 29 | 30/1 | 2.06/60 | 0.97/29 | Nat Chem Biol. 2017, 13(5):514-521 |
| 22 | 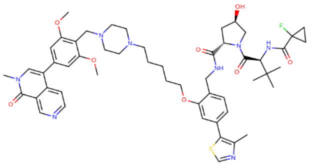 | 5.1 | 26/35 | 27/35 | 0.189/0.15 | 0.96/1 | J Med Chem. 2019, 62(2):699-726 |
| 1653 | 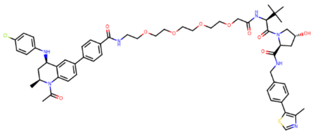 | 45/5 | 109 | 328/384 | 0.14/0.013 | 0.33/0.28 | J Med Chem. 2018, 61(2):504-513 |
| 310 | 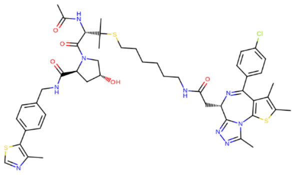 | 75/44 | 335 | 390/46 | 0.19/0.96 | 0.86/7.28 | Nat Chem Biol. 2017, 13(5):514-521 |
| 310 | 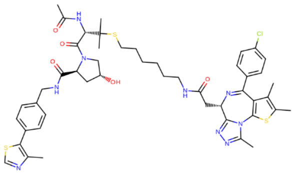 | \ | 110 | 578/24 | \ | 0.19/4.58 | Nat Chem Biol. 2017, 13(5):514-521 |
| 11 | 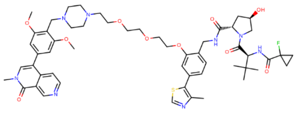 | 8.8 | 87/70 | 83/60 | 0.11/0.15 | 1.05/1.17 | J Med Chem. 2019, 62(2):699-726 |

Table S2. The statistic on toxicity enhancing factor $\psi$ of Molecular Glue.

| MG | POI/E3 pair | Ka(Binary) (nM) | Kd(Ternary) (nM) | Cooperativity $\psi$ or $\alpha$ | Quote from |
| --- | --- | --- | --- | --- | --- |
| Rapamycin | FKBP12/Mtor-FRB | 26,000 | 12 | 2,170 | *J Am Chem Soc 2005, 127(13), 4715–4721* |
| Lenadomide | CK1$\alpha$/CRBN | 30,000 | 300 | 100 | *J Med Chem. 2023, 11;66(9):6037-6046.* |
| NRX-103094 | $\beta$-catenin/$\beta$-TrCP | 60,000 | 62 | 967.7 | *Nat Commun, 2019, **10**, 1402* |
| Indisulam | **RBM39**/DCAF15 | 17,000 | 120 | 141.67 | *Nat Chem Biol. 2020,16, 7–14* |
| Indisulam | **RBM39/DCAF15** | 4,600 | 120 | 38.33 | *Nat Chem Biol. 2020,16, 7–14* |
| NRX-252114 | $\beta$-catenin/$\beta$-TrCP | 10,000 | 5.2 | 1,923 | *Nat Commun, 2019, **10**, 1402* |
| DP-005 | 14-3-3γ/p65_45$^{R}$ | 350,000 | 2,800 | 125 | *J Am Chem Soc.2020, 142(27):11772–11783* |
| DP-005 | 14-3-3γ/p65_bi$^{R}$ | 9,200 | 70 | 131.4 | *J Am Chem Soc.2020, 142(27):11772–11783* |
| DP-005 | 14-3-3γ/CFTR_bi | 13,300 | 2,100 | 6.3 | *J Am Chem Soc.2020, 142(27):11772–11783* |
| FC-A | 14-3-3γ/p65_bi$^{R}$ | 9,200 | 1,400 | 6.57 | *J Am Chem Soc.2020, 142(27):11772–11783* |
| FC-A | 14-3-3γ/p65_45$^{R}$ | 350,000 | 38,900 | 8.99 | *J Am Chem Soc.2020, 142(27):11772–11783* |
| FC-A | 14-3-3γ/CFTR_bi | 13,300 | 3,000 | 44.33 | *J Am Chem Soc.2020, 142(27):11772–11783* |
| Comp. 30 | 14-3-3/ChREBP$\alpha$ | 500,000 | 2,272 | 220 | *Nat Commun, 2025, **16**, 2110* |

| MG | POI/E3 pair | Ka(Binary) (nM) | Kd(Ternary) (nM) | Cooperativity $\psi$ or $\alpha$ | Quote from |
| --- | --- | --- | --- | --- | --- |
| CR8 | DDB1/CDK12 | 50,000 | 100 | 500 | *Nature. 2020, 585, 293–297* |
| Comp. 1 | 14-3-3/ChREBP$\alpha$ | 500,000 | 1,500 | 333 | *Nat Commun, 2025, **16**, 2110* |
| cc-220 | IKZF3/CRBN | 60 | 0.5 | 120 | *J Med Chem. 2017, 4;61(2):535-542* |
| cc-220 | IKZF1/CRBN | 60 | 1 | 60 | *J Med Chem. 2017, 4;61(2):535-542* |
| Rapamycin | **FKBP12**/FRAP | 0.2 | 12 | 0.02 | *Science. 1996, **273**: 239-242* |
| Rapamycin | FKBP12/**FRAP** | 26,000 | 12 | 2166.67 | *Science. 1996, **273**: 239-242* |
| E7820 | DCAF15/RBM39 | 2,900 | 160 | 18.13 | *Structure. 2019, **27**: 1625-1633.e3* |
| E7820 | DCAF15/RBM39 | 4,600 | 160 | 28.75 | *Structure. 2019, **27**: 1625-1633.e3* |
| CC0651 | **CDC34**/UBC | 267,000 | 19,000 | 14.05 | *Nat Chem Biol. 2014, **10**: 156-163* |
| Cannabidiol | **CA14**/DB21 | 2,000 | 43 | 46.51 | *Nat Commun. 2022, **13**: 815-815* |
| Cannabidiol | **CA14/DB21** | 19,000 | 43 | 441.86 | *Nat Commun. 2022, **13**: 815-815* |
| DNMDP | **PDE3A/SLFN12** | 320 | 65 | 4.92 | *Nat Commun. 2021, **12**: 4375-4375* |
| Fusicoccin | **14-3-3**/PMA2 | 66,000 | 700 | 94.29 | *Mol Cell. 2007, **25**: 427-440* |

| MG | POI/E3 pair | Ka(Binary) (nM) | Kd(Ternary) (nM) | Cooperativity $\psi$ or $\alpha$ | Quote from |
| --- | --- | --- | --- | --- | --- |
| Fusicoccin | **14-3-3/PMA2** | 2,500 | 700 | 3.57 | *Mol Cell. 2007, **25**: 427-440* |
| Cotylenin A | **14-3-3**/RAF1 | 60,000 | 20 | 3,000 | *ACS Chem Biol. 2013, **8**: 1869-1875* |
| Cotylenin A | **14-3-3/RAF1** | 350 | 20 | 17.50 | *ACS Chem Biol. 2013, **8**: 1869-1875* |
| Fusicoccin | **14-3-3/**RAF1 | 17,000 | 6,000 | 2.83 | *Mol Cell Biol 2010, **30**: 4698-4711* |
| Fusicoccin | 14-3-3/P53 | 14,000 | 1,700 | 8.24 | *FEBS Lett. 2017 **591**: 2449-2457* |
| FC-NCPC | 14-3-3/PAK6 | 400 | 100 | 4.00 | *Cell Chem Biol. 2020, **27**: 657-667.e6* |
| Fusicoccin | 14-3-3/ERα | 1,000 | 100 | 10 | *Proc Natl Acad Sci U S A. 2013, **110**: 8894-8899* |
| CLR01 | **CDC25C/5M36** | 5,000 | 2,750 | 1.82 | *J Am Chem Soc. 2017, **139**: 16256-16263* |
| Fusicoccin A-THF | **14-3-3/Gab2** | 500 | 190 | 2.63 | *Chem Med Chem. 2016, **11**: 911-918* |
| Fusicoccin | **14-3-3/TASK-3** | 1,460 | 50 | 29.20 | *Chem Biol. 2013, **20**: 583-593* |
| Fusicoccin A aglycone | **14-3-3/TASK-3** | 1,460 | 480 | 3.04 | *Chem Biol. 2013, **20**: 583-593* |
| Fusicoccin J aglycone | **14-3-3/TASK-3** | 1,460 | 560 | 2.61 | *Chem Biol. 2013, **20**: 583-593* |
| Fusicoccin H | **14-3-3/TASK-3** | 1,460 | 550 | 2.65 | *Chem Biol. 2013, **20**: 583-593* |

| MG | POI/E3 pair | Ka(Binary) (nM) | Kd(Ternary) (nM) | Cooperativity $\psi$ or $\alpha$ | Quote from |
| --- | --- | --- | --- | --- | --- |
| 6-O-Me-FC-H | **14-3-3/TASK-3** | 1,460 | 70 | 20.86 | *Chem Biol. 2013, **20**: 583-593* |
| FC-NAc | **14-3-3/TASK-3** | 450 | 14 | 32.14 | *Angew Chem Int Ed Engl. 2018. **57**: 13470-13474* |
| Pomalidomide | CRBN/IKZF1(ZF2) | 157 | 2,314 | 0.07 | *Science. 2018, 12(2): 362(6414)* |
| Pomalidomide | CRBN/ZF2-3 | 250 | 53 | 4.72 | *Science. 2018, 12(2): 362(6414)* |
| Pomalidomide | CRBN/ZNF692(ZF4) | 157 | 2314 | 0.07 | *Science. 2018, 12(2): 362(6414)* |
| CC-885 | **CRBN**-GSPT1 | 71 | 1.8 | 39.44 | *Nature. 2016, **535**: 252-257* |
| S-Lenalidomide | CRBN-CK1α | 180 | 75 | 2.40 | *Nature. 2016, **532**: 127* |
| S-Lenalidomide | CRBN-CK1α | 2000 | 75 | 26.67 | *Nature. 2016, **532**: 127* |
| NRX-103094 | β-TRCP/ β-catenin | 272 | 0.6 | 453.33 | *Nat Commun. 2019, **10**: 1402-1402* |
| NRX-2663 | β-TRCP/ β-catenin | 689 | 54.8 | 12.57 | *Nat Commun. 2019, **10**: 1402-1402* |
| GW6471 | SMRT/1KKQ | 500 | 1600 | 0.31 | *Nature, 2002, **415**: 813-817* |
| GW6471 | **SMRT/1KKQ** | 8000 | 1600 | 5.00 | *Nature, 2002, **415**: 813-817* |
| BMS-493 | PAR/N-CoRNR1 | 1800 | 200 | 9.00 | *Nat Struct Mol Biol. 2010, **17**: 801-807* |
